# Gough Island mice (*Mus musculus domesticus*) shelter pups less than mainland mice and novelly modify their cage environment

**DOI:** 10.64898/2026.12.19.775427

**Authors:** Mark J. Nolte, Madeline L. Michaelis, Elizabeth A. Peterson, Jake Gutkes, Bret A. Payseur

## Abstract

Behaviorally, island populations are distinguishable from mainland populations in measures of exploration, docility, sociality, aggression and vigilance. Island-specific manifestations of these behaviors reflect frequent ecological conditions on islands that include changes in predation risk, niche competition, density of conspecifics, and access to resources. While individual responses to these conditions are regularly documented, parenting behavior in island populations is less studied. We used three inbred house mouse lines derived from a population on remote Gough Island to test the hypothesis that parenting behavior differs between them and two mainland inbred mouse lines. We show that the world’s largest wild mice from Gough Island shelter their pups less frequently and are less disturbed by shelter disruptions than mainland mice, even though there is no difference in their responses to pup absence. Further, when parenting, Gough Island mice modify their cage environment in novel ways that are consistent with ecological conditions on Gough Island. Because these phenotypes differ between inbred lines raised in a common laboratory environment, they represent inherited, evolved behaviors. The average score of a pup-sheltering behavior exhibited by parental F1 mice generated from crosses between Gough Island and mainland mice was halfway between the average scores of Gough Island and mainland pairs, suggesting that pup-sheltering behavior is influenced by additive genetic effects. Our discoveries expand our understanding of island syndromic behaviors to parental care. Moreover, our results indicate that Gough Island mice can be used to investigate the genetic and neural substrates leading to diverse parenting behaviors.

## Introduction

Representative amphibian, bird, fish, mammal, and reptile species build nests, broadly categorized as temporally durable structures constructed from available resources via dedicated behaviors (Barber, 2013; Bessa et al., 2022; Dalgetty and Kennedy, 2010; Deeming, 2023a; Deeming, 2023b; Du et al., 2023; Healy, 2022; Healy et al., 2023). Nests serve numerous purposes related to organismal development, survival, and reproduction. Nests provide locations for sustained environmental buffering, rest or sleep, parturition and offspring care, torpor maintenance, and predator evasion (Bult and Lynch, 1997; Deeming, 2023a; Deeming, 2023b; Lewarch and Hoekstra, 2018).

Rodents are prominently represented among nest-building mammals. In a recent survey, Deeming (2023b) found that 47 of 93 mammalian nest users were small rodents. Deer mice (King et al., 1964; Sealander, 1952), oldfield mice (King et al., 1964), Florida mice (King et al., 1964), cotton mice (Layne, 1969), white-footed mice (Layne, 1969; Lynch, 1974; Sealander, 1952; Vogt and Lynch, 1982), harvest mice (Hutchings et al., 2025), flying squirrels (Merritt et al., 2001; Muul, 1968), and house mice (Bult and Lynch, 1997; Gaskill et al., 2013; Lynch and Hegmann, 1972; Lynch and Hegmann, 1973; Lynch and Possidente, 1978) all use nests to thermoregulate or modify nest construction based on geographic or experimental temperature variability.

Studies of house mice suggest that nest construction has adaptive value. Like other small rodents (Lynch, 1973), house mice exhibit plasticity in nest construction in response to temperature. In the cold, individually housed or nursing inbred mice in small nests die more often than those in large nests, and numerous inbred lines of house mice build larger nests when confronted with decreases in temperature (Lynch and Hegmann, 1973; Lynch and Possidente, 1978). Wild mice derived from higher latitudes build larger nests than mice derived from lower latitudes (Ferris et al., 2021; Lynch, 1992; Phifer-Rixey et al., 2018; Plomin and Manosevitz, 1974).

Studies of house mice also demonstrate that variation in nest-building behavior has a genetic component. Different inbred or laboratory-reared lines raised in a common environment build nests of different sizes (Bult and Lynch, 1997; Estep et al., 1975; Ferris et al., 2021; Lee and Wong, 1970; Lynch, 1980; Lynch, 1992; Lynch and Hegmann, 1972; Lynch and Possidente, 1978; Phifer-Rixey et al., 2018; Tagawa et al., 2025). Fifteen generations of bidirectional, artificial selection produced an eight-fold difference between lines in the total weight of cotton pulled through the cage lid (Lynch 1980). Sauce et al. (2012) mapped quantitative trait loci for six nest phenotypes scored in F2 females from an intercross. In some mouse lines, nesting patterns are related to differences in hormonal control of thermal regulation and molecular indicators of non-shivering heat generation in scapular brown fat (Gaskill et al., 2013; Schneider et al., 1987).

For commensal species such as house mice that live in human structures, artificial shelters may be especially important for nest construction. While a nest is a shelter, a shelter does not necessarily have to be constructed by an organism. A shelter can be a temporally stable biotic or abiotic structure that is incorporated into a nest, or that furthers or accomplishes the purposes of a nest (Dooley and Dueser, 1990; Jensen et al., 2003; König and Lindholm, 2012). This principle is demonstrated by larger barn swallow colony sizes on farms with livestock stables than those without (Ambrosini et al. 2002) and the utilization of wall cavities and human-made construction clutter by house mice (Jensen et al., 2003; König and Lindholm, 2012). Behaviors directed at constructing, maintaining, and using a nest and incorporating and using an unmade shelter are not mutually exclusive, and likely are often mutually reinforcing. In the absence of shelter, laboratory house mice will give birth and nurse their offspring in an unsheltered nest. However, house mice provided with an artificial shelter (such as a nesting box or plastic dome/igloo) will often construct a nest within the shelter (König and Lindholm, 2012).

Although a role for temperature in the evolution of nest-building by small rodents has been established, the contributions of other ecological variables remain poorly understood (Berry and Bronson, 1992). In particular, though rodents respond both behaviorally and evolutionarily to predators (Dickman, 1992; Lagos et al., 1995; Eilam et al., 1999; Lima and Dill, 1999; Jensen et al., 2003; Eilam, 2005; Riskind and Rector, 2018; Deeming, 2023b), the effects of predation on nest construction are difficult to assess. House mice that have colonized remote islands, devoid of predators and uninhabited by humans, offer a special opportunity to examine the impact of predation and other ecological factors on the evolution of nesting behavior and shelter use.

House mice from Gough Island (Rowe-Rowe & Crafford, 1992; Gray et al., 2014) – a remote island in the South Atlantic Ocean – provide a useful system for evaluating how nesting behavior evolves in the absence of predators and commonly encountered shelters. Gough Island is home to no predators of house mice (Cuthbert et al., 2016) and lacks human-made structures that could serve as commensal shelters for house mice (except for a small meteorological station) (Jones et al., 2003; Rowe-Rowe & Crafford, 1992). Gough Island’s unusual environment likely shaped the evolution of other phenotypes, including exceptionally large size (Gray et al., 2015; Nolte et al., 2020; Nolte and Payseur, 2025; Parmenter et al., 2016; Payseur et al., 2023), enhanced exploration (Stratton et al., 2021; Stratton et al., 2023), and reduced anxiety (Stratton et al., 2021; Stratton et al., 2023). Considering the ecological conditions present on Gough Island, we predicted that mice from this island would exhibit evolved differences in shelter use and nest construction relative to mainland mice.

We report that during the suckling period, Gough Island mice shelter pups less frequently than mainland mice, despite showing similar parental interest in pup wellbeing. Gough Island mice are slower to respond to a change in shelter location and display a preference for rearing pups outside of a small shelter relative to mainland mice. Additionally, behaviors possibly related to nest construction or maintenance differ between Gough Island and mainland mice. Given that ample genetic and molecular tools are available for the biomedical and evolutionary study of house mice, these findings lay the foundation for discovering the genetic basis of evolved differences in sheltering and nesting behavior between island and mainland populations.

## Methods

### Mice and mouse husbandry

This study reports findings on five wild-derived inbred lines of the Western European house mouse (*Mus musculus domesticus*). Three lines come from laboratory colonies derived from wild live-caught mice from Gough Island shipped to the University of Wisconsin School of Veterinary Medicine Charmany Instructional Facility in 2009 (Gray et al., 2015). At the time of data collection, mice in Gough Line 1 (referred to as Gough/G L1) were inbred to the 12-18th generation of brother-sister mating, while mice in both Gough Line 2 (referred to as Gough/G L2) and Gough Line 3 (referred to as Gough/G L3) were inbred to the 18-20th generation. WSB/Eij (referred to as Mainland/M-U.S.) is an inbred line originally sourced from wild mice captured in Eastern Shore, Maryland. PERC/EiJ (referred to as Mainland/M-Peru) is an inbred line originally sourced from wild mice captured in Peru. The Mainland-U.S. and Mainland-Peru mice used in this study derived from mice purchased from The Jackson Laboratory (Bar Habor, ME) in 2009 (Mainland-U.S.) and 2018 (Mainland-Peru). All mice were kept in a temperature-controlled room (20-22.2 °C/68–72 °F) set on a 12-hour light/dark cycle (6 AM/6 PM). Two sizes of micro-isolator cages were used to house breeding pairs with and without pups: 7.5” W x 11.5” L x 5” H (standard; Ancare N10) and 10.5” W x 19” L x 6.5” H/8” H (large; Ancare N40/R20). All data was collected in standard-sized cages, with two exceptions: (1) Mainland-Peru mice were housed in large cages because this improved pup yield for other research purposes; (2) some mice were housed in large cages as part of the experimental manipulation of parent pup-sheltering behavior described below. Each standard cage received 1.5 cups of corn cob substrate (0.32 cm; The Andersons Lab Bedding) and 2 teaspoons of ALPHA-twist nesting material (Shepherd Specialty Papers), while large cages received 3 cups of corn cob substrate and 2 teaspoons of ALPHA-twist. Food (Envigo 2019 Teklad Global Diet) and water were provided *ad libitum*. Standard-sized cages were provided with one of three types of shelters: (1) red igloo (Bio Serv, K3327), 4 1/4” diameter x 2 1/4” tall, with three openings - 1 1/4” wide x 1 3/4” tall; (2) red, trapezoidal-rectangular “Club House” retreat (Alternative Design Manufacturing, CHE040302-R), 3.2ʺ width x 4.4ʺ depth x 2.25ʺ height, with two openings; and (3) red, rectangular, split-level “Safe Harbor” retreat (Bio Serv, K3583), 2.5” wide x 4.5” long x 2.75” high, with four openings. In standard-sized cages, igloos and “Club Houses” were used most often, while the “Safe Harbor” was used in 15 cages across all mouse lines assessed. All breeder pairs received one shelter except for Mainland-Peru mice, which received two shelters to improve pup yield for other research purposes. When supplied (see protocol below), large mouse cages were provided with a large red, green, or purple igloo with entrance, 7.75” long x 6” diameter x 3” height, with one opening.

### Ethical Note

All protocols were approved by the University of Wisconsin-Madison Institutional Animal Care and Use Committee in compliance with the US National Research Council’s Guide for the Care and Use of Laboratory Animals, the US Public Health Service’s Policy on Humane Care and Use of Laboratory Animals, and Guide for the Care and Use of Laboratory Animals. All observations and manipulations were done in the course of mouse line maintenance; that is, to ensure propagation of the mouse lines in our research colony, the breeding pairs and their offspring used in this study would have been generated regardless of whether observational and experimental data were collected. The behaviors recorded in this study depended on access to enrichment materials, including shelters and nesting material. In one experiment in this study, shelters were either placed over or opposite post-natal day 5 pups; in these cases, the mice still had access to the shelter and nesting material – enrichment materials were never removed. In another experiment, mice had access to nesting material but not a shelter for 5 days post-parturition, after which mice had access to the shelter until the pups were weaned.

### Data and statistical statements

Raw data tables used for all figures and statistical analyses are available in Supplemental Table 1. All parametric and non-parametric statistical tests were implemented in R software (R version 4.3.1) (R Core Team 2023).

### Recording and comparing pup-sheltering and adult-sheltering behavior

We aimed to quantify differences in how often pairs of mice from different lines maintained their pups inside and outside a provided shelter. In this study, pup-sheltering behavior refers to the position of pups (or dams and sires) inside a cage relative to a provided shelter. Pups were recorded as *in* the shelter (all pups), *out of* the shelter (all pups), or *partially in/out of* the shelter (one or more pups in the shelter and/or one or more pups outside of the shelter) from day 0 (birth) to day 21 (weaned). In most analyses, pups recorded as *out* and *partial* are considered together. By analogy to natural conditions, any pup without shelter is likely more vulnerable to external threats than a sheltered pup and as such any exposed pup represents a behavior of note.

Offspring were housed with both parents until they were weaned 21 days after birth. The position of pups relative to a shelter is mostly determined by parental behavior up to 10 days after birth because the pups are minimally mobile. After day 10, when pups are more mobile, their observed position likely reflects a mixture of pup and parental preference (The Jackson Laboratory, 2026). We divided our analyses of pup-sheltering behavior into two groups: 0-10 days to capture only parental preferences (day 0 + days 1-10 = 11 observations), and 11-21 days to capture pup and parental preferences (days 11-21 = 11 observations). Pup-sheltering data is presented if 8 or more observations are available for a given pair out of 11 possible observations for both days 0-10 and days 11-21 (Supplemental Figures 1, 5). Parental pup-sheltering behavior is reported for each pair as a proportion of time that pups were recorded outside a shelter (outside pup proportion).

To handle proportions and clustering near 0 or 1 in some lines, non-parametric statistical tests were used to compare pup-sheltering behaviors. To determine whether mouse line affected the outside pup proportion we used Kruskal-Wallis tests. To determine which lines differed in their pup-sheltering behavior, the Kruskal-Wallis tests were followed up with *post hoc* tests. Such *post hoc* tests are similar to repeated Wilcoxon rank-sum tests with multiple comparison corrections to decrease the Type I error rate (Siegel and Castellan, 1988). Mouse line comparisons were conducted both on all pairwise comparisons (with a strict correction for multiple comparisons) and on a reduced number of comparisons by selecting a base mouse line to which other lines would be compared (with a moderate correction for multiple comparisons). The Kruskal-Wallis test statistic is reported as *H*, followed by the degrees of freedom in parentheses. *Post hoc* pairwise and focused comparisons are reported as *differences* and *critical values*, with the reported values for *differences* needing to exceed the *critical values* to achieve statistical significance. Kruskal-Wallis tests with *post hoc* comparisons were implemented in the R package *pgirmess* (2.0.3). Where Kruskal-Wallis tests are used to assess other behavioral comparisons beyond pup sheltering in this report, we follow the procedure outlined above.

While recording adult sheltering behavior (both with and without pups), it was noted if the pair, female partner, or male partner was in or out of the shelter. If the sex of an adult mouse outside the shelter could not be determined, then it was noted that an “unknown” adult was outside the shelter (implying that the other pair member was inside the shelter). When reporting sheltering behavior for pairs *without* pups across time, only if both parents were outside the shelter was it scored as “out” of the shelter; conversely, both parents had to be together in the shelter to be scored as “in”. These criteria permitted an assessment of how body size and related thermoregulatory concerns might impact sheltering adults. In contrast, when reporting sheltering behavior for pairs *with* pups across time, pairs were considered “in” the shelter if one or both parents were in the shelter. These criteria permitted an assessment of how body size and related thermoregulatory concerns might impact co-sheltering adults or one adult with their sheltered litter.

To study sheltering behavior across time, whether by hours or days, sheltering data was pooled across pairs and the proportion of pairs displaying a behavior – adult partners outside the shelter, or pups outside the shelter, for example – was calculated and plotted. Because there are not replicate parturitions for each pair (or enough pairs), statistical analyses were not conducted on time-plotted data that included units of days or hours. For each pup-sheltering and parent-sheltering record, a within-hour time stamp was recorded without rounding. For example, 2:01 PM, 2:31 PM, and 2:59 PM would all be recorded as 2 PM. A supervised research group scored daily pup-sheltering behavior when personal schedules permitted. As such, there is unequal representation of pup-sheltering scores across time. Time data is presented if 8 or more observations are available for a given hour and mouse line.

If possible, cages were not disturbed in any way while scoring the pup- or adult-sheltering behavior. If needed, and rarely, cages were gently lifted and pulled out of their shelving slot (not slid out) so that scoring could take place.

### Assessing the relationship between pup-sheltering behavior and litter size

To determine whether adult body size had a major effect on pup-sheltering behavior, the relationship between pup sheltering and litter size was evaluated for two temporal groups: 0-10 days and 11-21 days. We used the non-parametric Spearman’s correlation coefficient (rho) to assess the correlation of ranked pup-sheltering behavior and ranked litter size.

### Shelter position manipulation in standard-sized cages

To assess the magnitude of the motivation to engage in line-specific pup-sheltering behavior, shelter positions within cages were manipulated and the response time to such manipulations by mouse pairs was recorded. To determine how quickly pairs return their pups to their line-specific preferred position (either within or outside of the shelter), shelters were manipulated 5 days after parturition. On day 5, if pups were inside the shelter, then the shelter was gently lifted and placed on the opposite side of the cage (pups were not touched in this process). On day 5, if pups were outside the shelter, then the shelter was gently lifted and placed over the pups (pups were not touched in this process). Daily observations were made (and counted) until pairs returned pups to their original position relative to the shelter.

Differences between lines were evaluated using the non-parametric Wilcoxon rank-sum test. The Wilcoxon rank-sum test statistic is reported as *W*; the median (*Mdn*) and effect size of the difference between groups (*r*) is also reported.

### Shelter position manipulation in large cages

To determine whether shelter size influences line-specific pup-sheltering behavior, we assessed pup-sheltering behavior in the presence of a large igloo with one entrance (see above). The volume of this igloo is greater than all other shelters used in standard-sized cages (see above). Large igloos did not fit in standard-sized cages and pairs had to be housed in large cages (see above). In these conditions, all surveyed pairs chose to house their pups within the large igloo from the date of birth onward. To assess the magnitude of the motivation to house pups in a large igloo in a large cage, pairs were permitted to produce a litter in the absence of a shelter. On day 5 post-birth, a large igloo was provided on the side of the cage opposite the nest and pups. Daily observations were made (and counted) until pairs moved pups into the large igloo. Differences between lines were evaluated using the Wilcoxon rank-sum test.

### Pup retrieval

We sought to measure the responsiveness of line-specific pairs to pups. We measured the time it took for female parents to retrieve 7-day-old pups that had been removed from their cage. In these experiments the cage was positioned within an opaque Rubbermaid bin (16.7” height x 32.3” length x 24.4” depth) with the side of the cage containing the shelter facing away from the researcher. The male partner was temporarily removed to a clean cage and all the pups were temporarily moved to the inverted cage lid outside the Rubbermaid bin. The female partner was left in the home cage and the food hopper was returned to the home cage in such a way that a 3-4 inch gap was opened between the lip of the hopper and the side of the cage. This gap eventually permitted the return of a pup(s) to the cage. Once the male and pups were removed from the home cage, the researcher remained out of sight, still, and quiet for 1 minute and 30 seconds. A pup was then selected at random, imprinted with a lab-specific identification, and returned to the side of the cage opposite the cage shelter. Occasionally, a delay beyond 1 minute and 30 seconds occurred if the female was not in the side of the cage opposite to where the returned pup was to be placed. The time was recorded between the moment the pup was placed onto the cage substrate and the moment the female secured the pup in her mouth. After the female released the first pup, or after 30 seconds, a second pup was added to the cage and retrieval time for the second pup was recorded, exactly as had been done with the first pup. While recording the pup retrieval time, researchers stayed as far away from the Rubbermaid bin as they could while still seeing the moment the female secured her pup. An ANOVA with line as main effect and an interaction term between line and trial (trials 1 and 2 are equivalent to retrieving pup 1 and 2, respectively) was used to evaluate the effect of line and trial on pup retrieval time.

### Nesting and environment modification behaviors

To accompany our assessment of pup-sheltering differences between the lines, additional behaviors related to pup care were quantified, including the placement of nesting material and the modification of cage substrate. Three parenting-adjacent behaviors were measured in pairs of mice. The three behaviors were the weight of the nesting material inside the shelter, the weight of the nesting material stuffed into the wire rung gaps of the food hopper, and the height of the substrate incline (or berm) created as mice push substrate against their cage walls and corners. All behaviors were scored 7 days after pairing (pre-parturition). Additionally, the weights of nesting material in the shelter and food hopper were measured at two post-parturition time points: 7 days and 21 days (at weaning). The incline height was measured at three post-parturition time points: on the litter birth date, 7 days, and 21 days(at weaning). For incline height, the height of the incline on the litter birth date and 7 days after parturition could be confounded because our animal care protocol allowed the delay of cage-cleaning turnovers for up to 10 days after birth. Thus, for a particular pair, only one of these two scores were used in our quantification of incline height differences between lines. Specifically, if a pair had both a litter-birth-date and 7-day-after-parturition incline score, only the 7-day-after-parturition score was used. If a pair had only a litter-birth-date incline score (and not a 7-day-after-parturition score), it was used in the behavioral comparisons. In summary, for all three behaviors – within-shelter bedding weight, hopper bedding weight, and incline height – records from three time points were used: 1 pre-parturition score and 2 post-parturition scores. In the evaluation of line-specific behaviors and for statistical tests, all post-parturition measurements for a class of behaviors were pooled. This is justified for two reasons. First, all post-parturition behavioral measurements occurred when both pairs and offspring were present together, giving them a shared context. Second, the post-parturition measurements were independent of one another. For incline height and within-shelter bedding weight, cage-cleaning changeouts occurred between each time point, resetting fully the conditions of the cage to a scenario wherein cage materials (substrate and bedding) were completely unmanipulated by mouse pairs; pairs had to engage in phenotype-producing behaviors anew. For food hopper bedding weight, the weight of bedding obtained from the hopper was returned to the cage substrate after measurement requiring pairs to engage in hopper stuffing anew. In summary, all measurements taken after a litter was born were compared to measurements taken 7 days after mice were paired (when no pups were present).

Each pair’s nesting material was weighed in a sterile disposable polystyrene weighing dish on a Torbal AGN100 Internal Calibration Analytical Balance (100 g x 0.0001 g). Nesting material was gently returned to the cage’s substrate after weighing.

Incline height was measured in centimeters to the nearest millimeter. Two substrate heights were measured: (1) the steepest incline observed in the corner or along the wall of the cage (measured from the base of the cage to the peak of the incline), and (2) the height of the substrate opposite the highest point of the incline peak (usually in the corner opposite the incline). Incline height was quantified as measurement (1) minus measurement (2). If possible, cages were not disturbed in any way while incline heights were measured. If needed, and rarely, cages were gently lifted and pulled out of their shelving slot (not slid out) and placed on a flat surface where measurements could be rapidly taken.

Non-parametric statistical tests were used to compare within-shelter bedding weight, food hopper bedding weight, and incline height phenotypes. Nesting and environment modification behaviors were analyzed using Kruskal-Wallis tests, followed by *post-hoc* pairwise or focused comparisons between groups, as described above in the section for pup-sheltering behavior. For the hopper-bedding-weight phenotype, a two-group Wilcoxon rank-sum test and an all-group pairwise Wilcoxon rank-sum test with a Bonferroni multiple comparison test were also used to supplement the Kruskal-Wallis test.

## Results

### Gough Island pups are found outside shelters more often than mainland pups

From 0-10 days post-birth, when pup position is dependent on parental behavior, lines differed in the proportion of days that offspring were observed outside of a shelter (Kruskal-Wallis *H*_4_ = 54.9, *P* < 0.001) (Figure 1A). The median proportion of time pups were outside the shelter (outside pup proportion) for Gough Lines 1, 2, and 3 was 1, 0.64, and 0.90, respectively. In contrast, the median outside pup proportion for Mainland-Peru and Mainland-U.S. mice was 0.36 and 0, respectively. Pairwise *post hoc* comparisons of mean ranks revealed significant differences between all Gough lines and the Mainland-U.S. line (Supplemental Table 2A). Pairwise *post hoc* comparisons of mean ranks also showed that Gough Line 1 was significantly different from Gough Line 2 and from Mainland-Peru mice from 0-10 days post-birth (Supplemental Table 2A).

**Figure 1.**
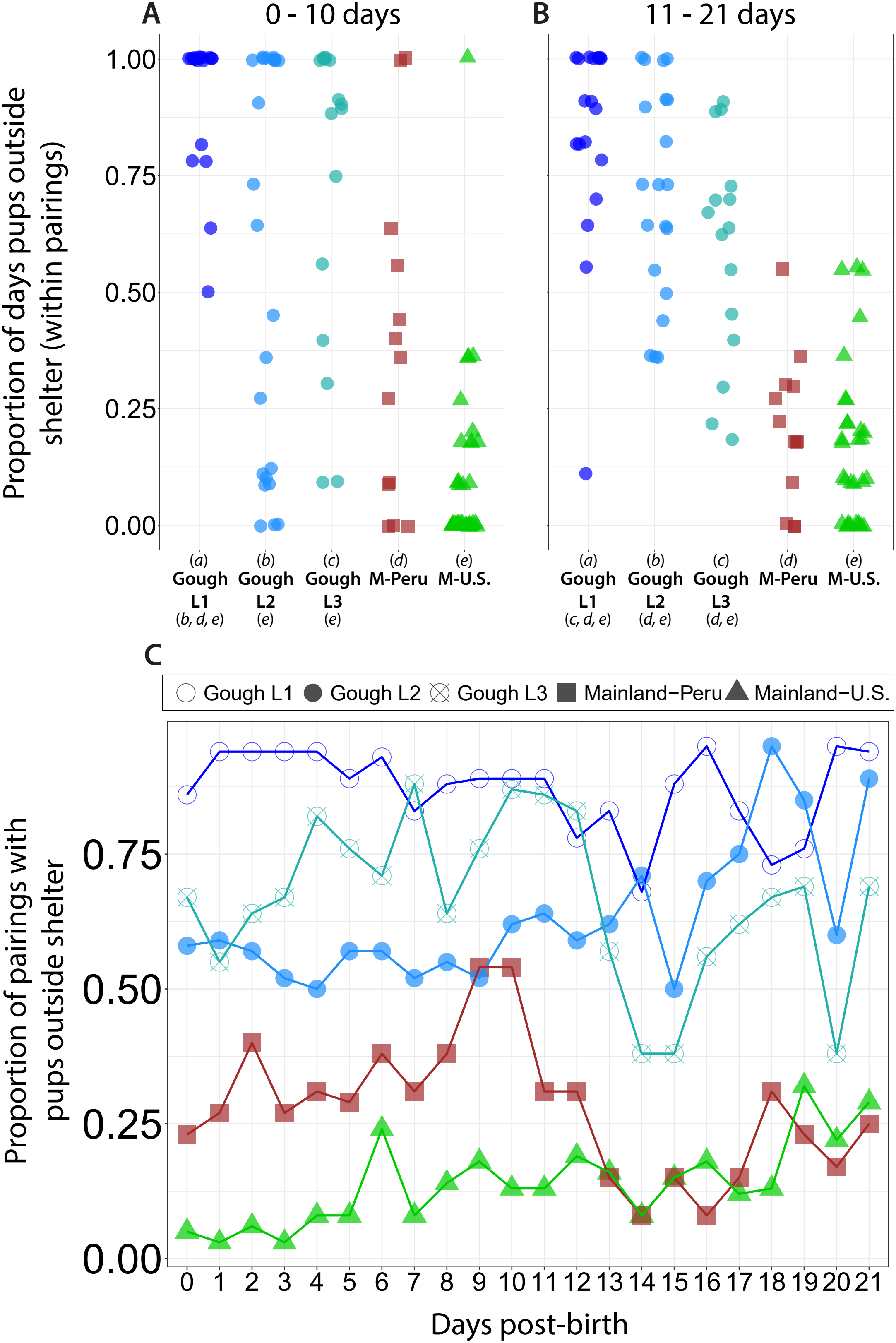
Pup-sheltering differences in pairs of Gough Island and Mainland house mice. (A) For a given pair, point-shapes represent the proportion of days pups were recorded outside a shelter from birth until post-natal day 10. (B) For a given pair, point-shapes represent the proportion of days pups were recorded outside a shelter from post-natal day 11-21. (A, B) Below each tick mark on the x-axes, each house mouse line is designated by an italicized lowercase Roman letter (e.g. *a*, *b*, *c*, etc.). Below the name of a given focal house mouse line (e.g. Gough Line 1 = Gough L1), the list of Roman letters, if present, indicates which lines are significantly different from the focal line. (C) Point-shapes represent the proportion of line-specific pairs recorded with pups outside the shelter on a given post-natal day. (See Supplemental Figure 1 for the number of pair-observations – or count – that contributed to each post-natal day proportion.)

**supplemental Table 2.** Focused comparisons of the mean ranks (post-hoc) tests after base Kruskal-Wallis test: (A) days 0-10; (B) days 11-21. *All pairwise comparisons (n=10 comparisons); qualitative criteria to accept difference as significant = strict. (Base K-W test: (A) H(4) = 54.9, *p* < 0.001; (B) H(4) = 64, *p* < 0.001.) ^Three Gough lines only (n=3 comparisons); qualitative criteria to accept difference as significant = moderate. (Base K-W test: (A) H(2) = 7.9, p < 0.05; (B) H(2) = 10.6, p < 0.01)

| (A) days 0-10 |  |  |  |  |
|  | **Gough L1** | **Gough L2** | **Gough L3** | **Mainland-Peru** |
|---|---|---|---|---|
| **Gough L2** | ^Diff = 13.6, Crit. diff. = 12.5 |  |  |  |
| **Gough L3** | Not significant | Not significant |  |  |
| **Mainland-Peru** | *Diff = 45.7, Crit. diff. = 31.7 | Not significant | Not significant |  |
| **Mainland-U.S.** | *Diff = 57.6, Crit. diff. = 25 | *Diff = 34.8, Crit. diff. = 23.1 | *Diff = 44.6, Crit. diff. = 26.1 | Not significant |
| (B) days 11-21 |  |  |  |  |
|  | **Gough L1** | **Gough L2** | **Gough L3** | **Mainland-Peru** |
| **Gough L2** | Not significant |  |  |  |
| **Gough L3** | ^Diff = 17.4, Crit. diff. = 13 | Not significant |  |  |
| **Mainland-Peru** | *Diff = 50.6, Crit. diff. = 28.7 | *Diff = 41, Crit. diff. = 28.4 | *Diff = 31, Crit. diff. = 30.2 |  |
| **Mainland-U.S.** | *Diff = 54.8, Crit. diff. = 23.3 | *Diff = 45.2, Crit. diff. = 22.9 | *Diff = 35.1, Crit. diff. = 25.1 | Not significant |

For 0-10 days, the distribution of Gough Line 2 observations was bimodal (Hartigan’s dip test, *D* = 0.14, *P* = 0.0004) (Figure 1A). During this period, 8 of 23 pairs permitted pups outside their shelters for just 1 or 0 days, whereas 9 of 23 pairs permitted pups outside their shelters for the full 11 days. Interestingly, the behavior of 4 Gough Line 2 pairs was recorded for two parturitions, so pair behavior in relation to their pups can be compared. In two instances, parental behavior was similar across the two litters: for one pair, pups were outside the shelter for 1 and then 0 days; for the other pair, pups were outside the shelter for the full 11 days in both cases. The remaining two cases exhibited vastly different parenting behavior across the two parturitions: one pair maintained pups outside the shelter for 1 and then 11 days, whereas the second pair maintained pups outside the shelter for 4 and then 11 days.

From 11-21 days post-birth, when pup position is likely the result of both parental and pup behavior, lines differed in the proportion of days that offspring were observed outside of a shelter (*H*_4_= 64, *P* < 0.001) (Figure 1B). The median outside pup proportion for Gough Lines 1, 2, and 3 was 0.91, 0.73, and 0.64, respectively. In contrast, the median outside pup proportion for Mainland-Peru and Mainland-U.S. mice was 0.18 and 0.1, respectively. Pairwise *post hoc* comparisons of mean ranks revealed significant differences between all Gough lines and both mainland lines (Supplemental Table 2B). Furthermore, comparisons of mean ranks among only the Gough lines showed that Gough Line 1 was significantly different from Gough Line 3 (Supplemental Table 2B).

Looking across the full 21 days of the suckling period provided further insight into parenting and pup behavior relative to shelter use (Figure 1C; Supplemental Figure 1). Such observations were based on evaluating behaviors across pairings (though there were not enough repeated parturition records per pair for statistical analyses). Across the suckling period, the proportion of pairs with pups outside the shelter was greater for all Gough lines than for Mainland-U.S ; the proportion of pairs with pups outside the shelter never exceeded 0.32 (day 19) for Mainland-U.S. mice. Mainland-Peru pairs behaved most similarly to Mainland-U.S. pairs. More Gough pairs exhibited unsheltered pups than Mainland-Peru pairs except for days 9 and 10, and on days 14, 15, and 20 Gough Line 3 pup sheltering behavior was comparable to that of Mainland-Peru across days 2-10. The behavior of all 5 lines was qualitatively more distinguishable in the first half of the suckling period. As was demonstrated when considering within-pair proportion out data (Figure 1A, B), the three Gough lines displayed line-specific parenting behaviors, especially from days 0-12, precisely when patterns are likely dictated more by parents than their relatively immobile pups.

The patterns of separation between all lines were diminished in the latter half of the suckling period, though the proportion of pairs with pups outside a shelter continued to be consistently higher in Gough lines than mainland lines (Figure 1C). Additionally, in the latter half of the suckling period, from 11-21 days, the count of pairs that provided one or more partial observations (some pups sheltered, some not) was significantly greater than it was from 0-10 days across all mouse lines (χ2_2_, (N = 59) = 61.3, *P* < 0.001) (Supplemental Table 3). These results could be capturing transits of increasingly mobile pups to and from the shelter as well as parental efforts to regulate this mobility. From days 11-21, the proportion of Gough Line 2 pairs that provided at least one partial pup-sheltering observation (17 of 20 pairs, 85%) was more than twice as large as that for Mainland U.S. pairs (12 of 31 pairs, 39%) (Supplemental Figure 2). For Gough Line 2 pairs, in 21 of 39 (54%) partial observations, the majority of pups were outside the shelter. In contrast, for Mainland-U.S. pairs, in only 7 of 21 (33%) partial observations were the majority of pups outside the shelter (Supplemental Figure 2). The behavior highlighted by considering only partial observations mirrors the pup-sheltering preferences manifested by each line across the entire suckling period, with Gough Line 2 pairs maintaining pups outside the shelter more often than Mainland-U.S. pairs both temporally (Figure 1) and spatially (Supplemental Figure 2).

**supplemental Table 3.** Pairs more likely to exhibit pups both in and out of shelter (partial) in the latter half of the suckling period. One-sample chi-square goodness-of-fit test; degree of freedom for all tests = 2.

| **Line**<sup>a</sup> | **χ2** | **Sample size: Pairs with partial observations only** |  |  | ***p* -value** |
|  |  | **Days 0-10 only** | **Days 0-10 & Days 11-21** | **Days 11-21 only** |  |
|---|---|---|---|---|---|
| All lines combined<sup>b</sup> | 61.3 | 5 | 6 | 48 | <0.001 |
| Mainland-U.S. | 15.6 | 3 | 0 | 12 | <0.001 |
| Gough Line 2 | 15.6 | 0 | 4 | 13 | <0.001 |
| <sup>c</sup>All Gough lines combined | 48.1 | 0 | 5 | 32 | <0.001 |

<sup>a</sup>Could not individually calculate for Mainlan-Peru, Gough Line 1, and Gough Line 3 because the expected count in each cell was low and violated assumptions of the test.
<sup>b</sup> Includes lines excluded from individual line tests: Mainland-Peru, Gough Line 1, and Gough Line 3.
<sup>c</sup> Gough Lines 1, 2, and 3 considered together.

One igloo-shaped and two rectangular shelters were used to document outside pup proportion (see Methods). Shelter shape does not affect outside pup proportion (Supplemental Table 4)

**Supplemental Table 4.** Shelter type does not affect outside pup proportion. Wilcoxon rank-sum test conducted (A) between igloo and trapezoidal-rectangular shelters (without split-level shelters), and (B) between igloo and all rectangular shelters (trapzoidal + split-level). Shelter dimensions available in Methods.

|  |  | **Days 0-10** |  |  |  |  |  | **Days 11-21** |  |  |  |  |
| **Shelter types evaluated: igloo, trapezoidal-rectangular:** | **Line** | **W** | ***p* -value** | **Effect size** | **Igloo:<br>Sample size (Median outside pup proportion)** | **Trapezoidal-rectangular:<br>Sample size (Median outside pup proportion)** |  | **W** | ***p* -value** | **Effect size** | **Igloo:<br>Sample size (Median outside pup proportion)** | **Trapezoidal-rectangular:<br>Sample size (Median outside pup proportion)** |
|---|---|---|---|---|---|---|---|---|---|---|---|---|
| **(A) Without split-level** | Mainland-Peru | 24 | 0.17 | -0.38 | 10 (0.40) | 3 (0) |  | 24 | 0.15 | -0.4 | 10 (0.25) | 3 (0.09) |
|  | Mainland-U.S. | 98 | 0.15 | -0.25 | 18 (0) | 15 (0.09) |  | 79 | 0.38 | -0.17 | 15 (0.09) | 13 (0.18) |
|  | Gough Line 1<sup>a</sup> | 24 | 1.00 | 0 | 12 (1) | 4 (1) |  | 24 | 0.81 | -0.06 | 13 (0.91) | 4 (0.94) |
|  | Gough Line 2 | 70 | <0.05 | -0.54 | 16 (0.82) | 5 (0.10) |  | 39 | 0.39 | -0.20 | 15 (0.73) | 4 (0.64) |
|  | Gough Line 3 | 26 | 0.18 | -0.39 | 7 (1) | 5 (0.75 |  | 15 | 1.00 | 0 | 7 (0.62) | 4 (0.58) |
| **(B) With split-level coded as (=) trapezoidal-rectangular** | Mainland-Peru<sup>b</sup> | NA | NA | NA | NA | NA |  | NA | NA | NA | NA | NA |
|  | Mainland-U.S. | 146 | 0.40 | -0.14 | 18 (0) | 19 (0) |  | 81 | 0.12 | -0.28 | 15 (0.09) | 16 (0.19) |
|  | Gough Line 1<sup>a</sup> | 40 | 0.72 | -0.08 | 12 (1) | 6 (1) |  | 35 | 0.71 | -0.08 | 13 (0.91) | 6 (0.91) |
|  | Gough Line 2 | 77 | 0.16 | -0.29 | 16 (0.82) | 7 (0.11) |  | 44 | 0.62 | -0.11 | 15 (0.73) | 5 (0.64) |
|  | Gough Line 3 | 48 | 0.08 | -0.44 | 7 (1) | 9 (0.75) |  | 29 | 1.00 | 0 | 7 (0.62) | 8 (0.67) |

<sup>a</sup> Only line for which there was more data for split-level than trapezoidal rectangular shelters; thus split-level shelters were used in (a), and trapezoidal-rectangular coded as split-level shelters in (b).
<sup>b</sup> No split-level shelters were provided to Mainland-Peru cages.

### Additive genetic effects and both parents contribute to pup-sheltering behavior

The spectrum of phenotypic differences between lines raised in a common environment (Figure 1) demonstrates that the behavioral maintenance of pups within a shelter has a genetic component. To begin to explore the genetics of pup-sheltering behavior, we conducted reciprocal crosses between Gough Line 2 and Mainland-U.S. We paired the F1s with either Gough Line 2 or Mainland-U.S. and recorded the pup-sheltering behavior of these parents. Two advantages of these crosses merit mention. First, annotating pup placement relative to shelters included the contribution of two individuals, the parents. As such, the mean of the averages across the two types of pairings revealed the average F1 behavior independent of whether an F1 partner was Gough or mainland. Second, as these are reciprocal crosses, the distribution of behaviors within a pairing type permitted a qualitative evaluation of the relative contributions of females and males to the line-specific maintenance of pups within a shelter. When partnered with an F1, if the distributions of behavioral outcomes among female and male partners (paired to an F1) overlapped, then both females and males likely contributed to maintaining line-specific pup-sheltering behavior. In contrast, if the distribution of behavioral outcomes clustered together by the sex of the F1 partner, then one sex was more likely to be driving the observed behaviors within the inbred lines.

From 11-21 days post-birth, the overall mean (or median) outside pup proportion when behaviorally influenced by F1 mice – obtained from taking the average between the averages (or medians) of both F1 pairing types – was 0.39 (Figure 2, mean bar with diagonals). The midparent value (MPV) between Gough pairs and mainland pairs, whether for means (MPV = 0.44) or medians (MPV = 0.42), was close to this overall F1 mean/median. This similarity suggests that additive genetic effects contributed to parental pup-sheltering behavior. In both F1 pairing types, the distribution of pup-sheltering behavior did not obviously cluster by the sex of the F1 partner (Figure 2; spotted data points indicate the F1 partner is female). This pattern indicates that both females and males contributed to line-specific pup-sheltering behavior in Gough Line 2 and Mainland-U.S. mice. Similar patterns were seen when considering the outside pup proportion from 0-10 days (Supplemental Figure 3).

**Figure 2.**
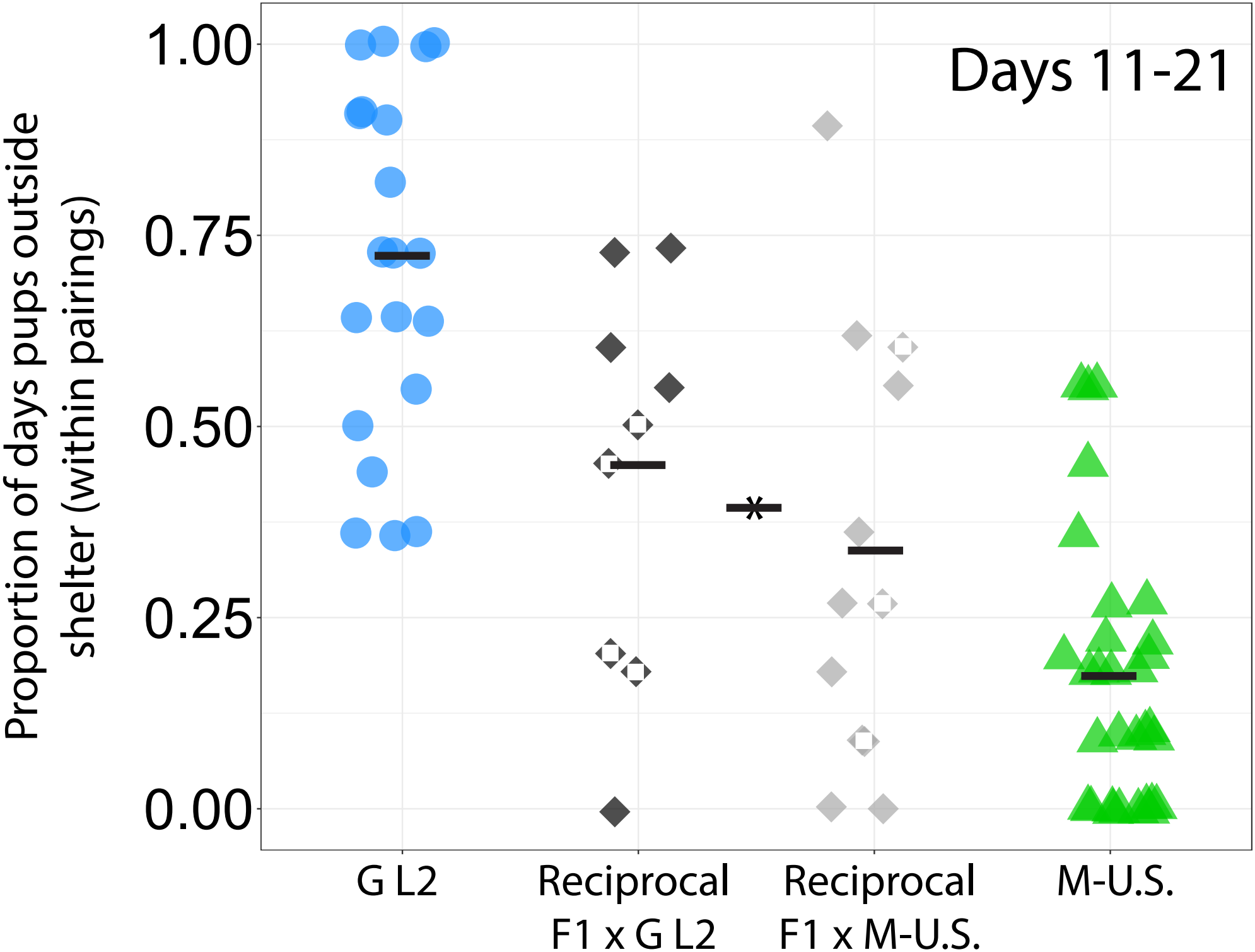
Pup-sheltering differences from post-natal days 11-21 in pairs of Gough Island-Line 2 (GL2), Mainland-U.S. (M-U.S.), reciprocal F1 x GL2, and reciprocal F1 x M-U.S. house mice. Within-cross mean proportion of days pups recorded outside a shelter indicated by horizontal bars. Horizontal bar with diagonal flags represents the overall mean proportion of time that pups were outside a shelter when behaviorally influenced by F1 mice – obtained from taking the average between the averages of both reciprocal F1 cross types (diamonds). Spotted diamonds indicate the F1 partner is female. = 31, *P* = 0.72) (Supplemental Table 5). For the 11-21 day period, no other line (including Gough mice) exhibited a significant correlation, nor was there a significant correlation when all Gough mice were jointly assessed with (*r*_s_ = 0.08, *N* = 53, *P* = 0.29) or without (*r*_s_ = 0.12, *N* = 47, *P* = 0.21) partial observations (Supplemental Table 5).

### Pup-sheltering behavior does not depend on litter size

Differences in body weight between island and mainland mice (Gray et al. 2015) have the potential to affect pup-sheltering behavior. We used a few indirect approaches to examine this possibility.

If pups were placed outside a shared shelter because the collective size of pups was too large (a conjecture especially relevant for the Gough mice), we might expect a positive correlation between litter size and the outside pup proportion. We searched for this correlation in two ways. First, we employed the same data set used to assess the outside pup proportion (see Figure 1). In that data set, pairs exhibiting partial pup-sheltering behavior (some sheltered, some not) had their litter scored as “out” to emphasize that unsheltered pups would likely be vulnerable to threats in nature. Second, we computed the correlation without partial observations.

From 0-10 days, whether partial pup positions were included or not, litter size and the outside pup proportion were not correlated (Supplemental Table 5). From 11-21 days, a significant correlation between litter size and the outside pup proportion (*r*_s_ = 0.45, *N* = 31, *P* = 0.006) for Mainland-U.S. mice disappeared when partial observations were removed (*r*_s_ = 0.2, *N*

**Supplemental Table 5.** Proportion of time pups are out of shelter is largely uncorrelated with litter size. Spearman’s rank-order correlation conducted with (a) partials removed, where partial = observations of pups both in and out of shelter, and (b) on all observations, partials included

|  |  | **Days 0-10** |  |  |  | **Days 11-21** |  |  |
| **Shelter observations evaluated: In, Out, plus:** | **Line** | **Rho** | ***p* -value** | **Sample size** |  | **Rho** | ***p* -value** | **Sample size** |
|---|---|---|---|---|---|---|---|---|
| **No Partials** | Mainland-Peru | -0.49 | 0.95 | 12 |  | -0.20 | 0.72 | 11 |
|  | Mainland-U.S. | -0.18 | 0.86 | 37 |  | 0.20 | 0.72 | 31 |
|  | Gough Line 1 | 0.24 | 0.18 | 17 |  | 0.22 | 0.20 | 18 |
|  | Gough Line 2 | 0.09 | 0.35 | 23 |  | 0.39 | 0.07 | 16 |
|  | Gough Line 3 | 0.07 | 0.41 | 16 |  | -0.15 | 0.69 | 13 |
|  | All Gough | 0.08 | 0.45 | 56 |  | 0.12 | 0.21 | 47 |
| **Partials included** | Mainland-Peru | -0.56 | 0.97 | 12 |  | -0.17 | 0.70 | 12 |
|  | Mainland-U.S. | -0.13 | 0.79 | 37 |  | 0.45 | 0.006 | 31 |
|  | Gough Line 1 | 0.26 | 0.16 | 17 |  | 0.24 | 0.17 | 18 |
|  | Gough Line 2 | 0.08 | 0.35 | 23 |  | 0.38 | 0.048 | 20 |
|  | Gough Line 3 | 0.07 | 0.41 | 16 |  | -0.27 | 0.83 | 15 |
|  | All Gough | 0.02 | 0.44 | 56 |  | 0.08 | 0.29 | 53 |

Note: No partial observations were recorded for Gough Line 3 from days 0 to 10.

Recorded partial pup positions were also evaluated separately from definitive all-in and all-out observations. Considering just partial observations, if more pups are outside the shelter than inside because the collective size of pups is too large, then a positive correlation between litter size and the within-litter percentage of pups outside the shelter would be expected. For both Gough Line 2 and mainland mice, litter size and the percentage of within-litter pups outside the shelter were not correlated (Supplemental Figure 2).

In another approach to assess the role of body size in pup-sheltering behavior, we used a subset of pairs for which we recorded the position of both pups and parents relative to the shelter. For these observations, half of the Gough Line 2 pairs sheltered with their pups, mirroring the behavior of both mainland lines. The other half did not shelter with their pups often (Figure 3). Though the sample size is small, a similar trend can be observed for Gough Line 3 (Figure 3). Average litter sizes are indistinguishable between Gough Line 2 pairs that sheltered with or without pups (*t*_5.4_ = 0.45, *P* = 0.67). Similar trends are observed when the data is split into days 0-10 and days 11-21 periods (Supplemental Figure 4).

**Figure 3.**
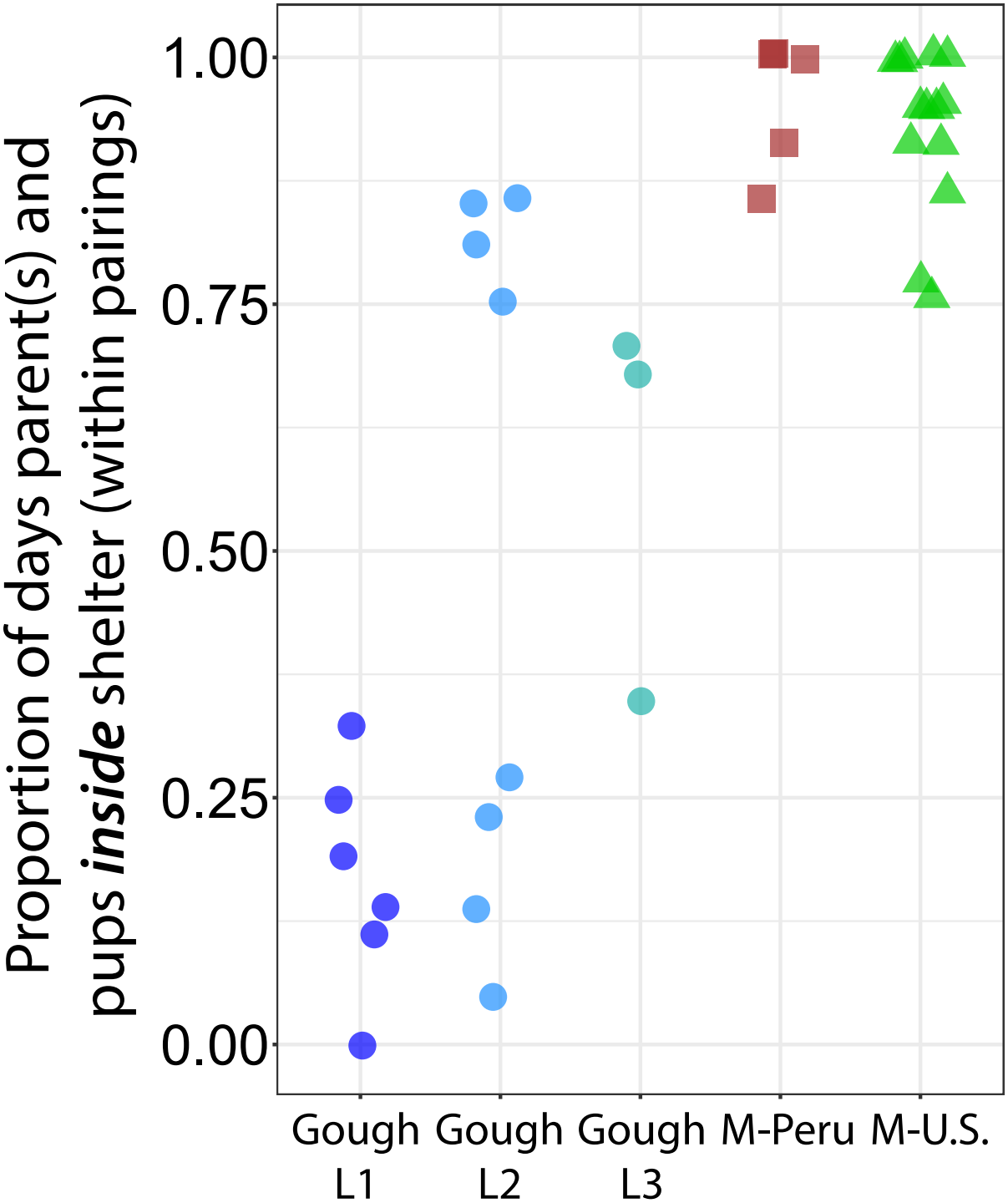
Pup-sheltering behavior is not determined by litter size, a proxy for pup body size. Point-shapes represent proportion of days that one or both parents were *inside* the shelter with their pups from post-natal days 0-21. Only pairs whose pup-sheltering behavior throughout the suckling period was recorded twice, for two different parturitions, are included in the plot. Eighteen or more observations contributed to each data point.

In a final approach that addresses whether body size affects pup sheltering behavior, we assessed hourly fluctuations in shelter use in adults and pups (Supplemental Figure 5). By summarizing information across pairs and asking what proportion of pairs were sheltering together at any given time, we discovered that, prior to parturition, as little as 10% (Gough Line 2) to 40% (Gough Lines 1 and 3) of pairs spend time outside their shelter from 11 AM to 1 PM (11:00-13:00) (Figure 4A). This shows that adult Gough mice dynamically co-shelter together despite their large size. Similarly, at certain hours of the day, Gough adults and pups are more likely to shelter together despite their large size. For example, relatively fewer parenting adults, whether alone or jointly, are outside their shelters at 10 AM (both Gough Lines 1 and 2) and again at 2 and 5 PM (14:00, 17:00, Gough Line 2) (Figure 4B). At those same hours, while the majority of Gough litters were recorded outside their shelters, not all were (Figure 4C). We asked on what day post-birth a female or male Gough Line 2 mouse would encounter a litter in its shelter that was equal to, or exceeded, the weight of its partner (Supplemental Table 6). For example, after just the 4th, 5th, or 6th day of birth, a Gough Line 2 female that is 8, 14, or 16 weeks old entering a shelter containing an average litter size would encounter an aggregate pup weight that exceeds the weight of an average male partner her same age (Supplemental Table 6).

**Figure 4.**
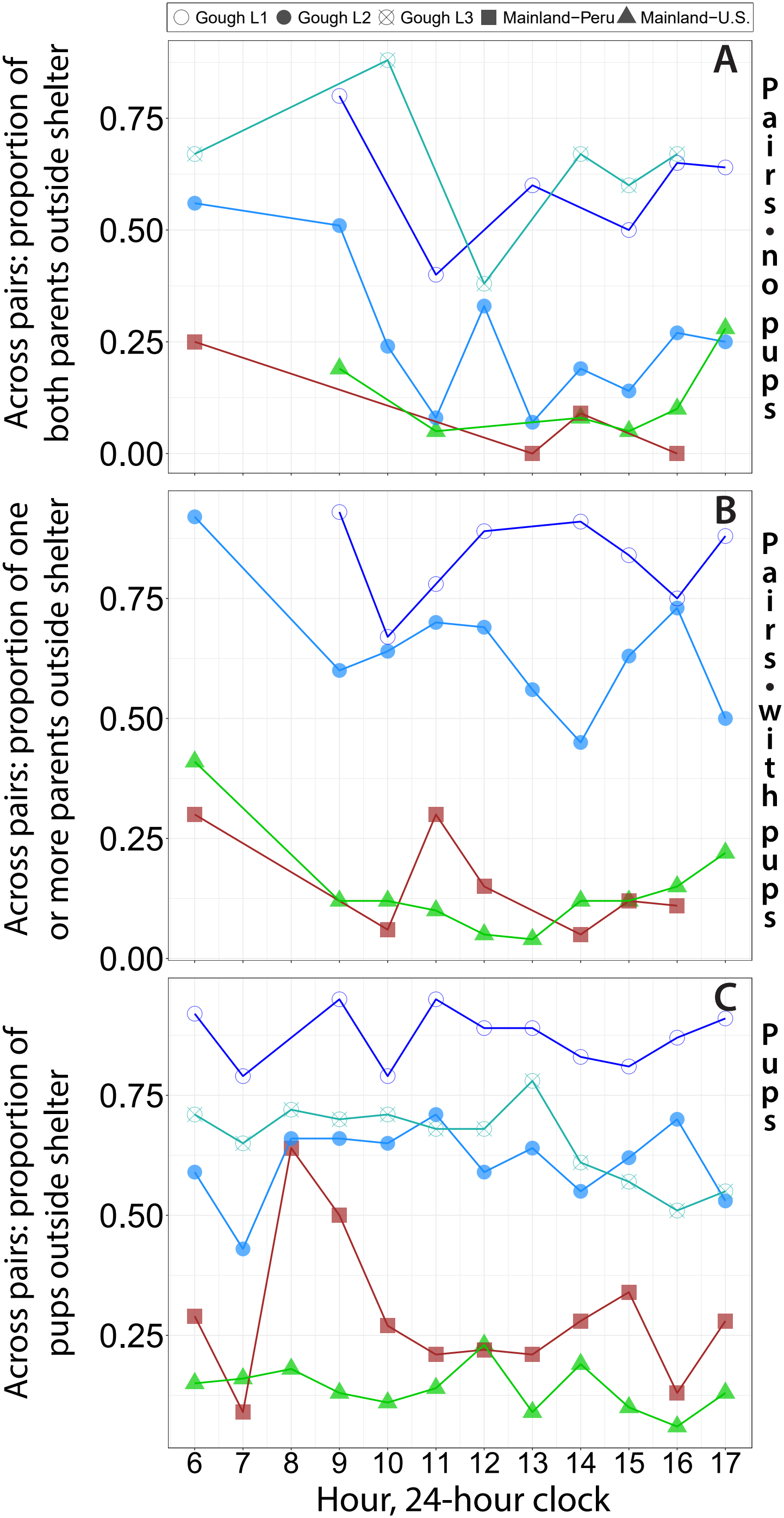
Pup-sheltering differences in pairs of Gough Island and Mainland house mice across the diurnal period. (A) Point-shapes represent the proportion of line-specific, pre-parturition pairs recorded simultaneously outside the shelter during a given diurnal (lights-on) hour. (See Supplemental Figure 5 for the number of pair-observations – or count – that contributed to each hourly proportion.) (B) Point-shapes represent the proportion of line-specific, post-parturition parents (one or both parents) recorded outside the shelter during a given diurnal hour. (See Supplemental Figure 5 for the number of pair-observations – or count – that contributed to each hourly proportion.) (C) Point-shapes represent the proportion of line-specific pairs recorded with pups outside the shelter at a given diurnal hour. (See Supplemental Figure 5 for the number of pair-observations – or count – that contributed to each hourly proportion.)

**Supplemental Table 6.** Gough Island-Line 2 average body weight (grams). Pair and pup weight relationships. Top set: Adult weights. Bottom set: Sex-averaged pup weights. (In parentheses*: Given average litter size = 6.6 pups, the post-birth day at which full litter weight ≤ adult female, adult male, or combined pair weight at a given age.) difference (*W* = 10.5; *N* = 15, *P* = 0.04, *r* = -0.54) (Figure 5B). Again, this experimental manipulation and its result were recorded during a period when pup placement depends on parental behavior.

|  | **Row (for comparison)** | **Sex** | **Weeks post-birth (potential age during pairing): Average adult weight** |  |  |  |  |  | **Comparison guide (compare within columns)** |
|  |  |  | **6** | **8** | **11** | **14** | **16** | **20** |  |
|---|---|---|---|---|---|---|---|---|---|
| **Top<br>set** | 1 | **Female-adult** | **15.5<sup>b</sup>** | 17.3 | 19.9 | 21.6 | 23.4 | 26.9 | compare to row 5 |
|  | 2 | **Male-adult** | **18.9<sup>d</sup>** | 19.7 | 21.8 | 23.5 | 25.2 | 27.7 | **compare to row 4<sup>c</sup>** |
|  | 3 | **Combined adult pair weight** | **34.4<sup>e</sup>** | 37 | 41.7 | 45.1 | 48.6 | 54.6 | compare to row 6 |
|  |  |  | **Sex-averaged pup weight (post-birth day\*)** |  |  |  |  |  |  |
| **Bottom<br>set** | 4 | **Litter ≤ Female-adult weight^** | **2.1 (day 3)<sup>a</sup>** | 2.6 (day 4) | 3 (day 5) | 3 (day 5) | 3 (day 5) | 3.7 (day 6) | **compare to row 2<sup>c</sup>** |
|  | 5 | **Litter ≤ Male-adult weight<sup>//</sup>** | 2.6 (day 4) | 2.6 (day 4) | 3 (day 5) | 3 (day 5) | 3.7 (day 6) | 4.2 (day 7) | compare to row 1 |
|  | 6 | **Litter ≤ Combined pair weight<sup>//</sup>** | 5.2 (day 9) | 5.2 (day 9) | 6.3 (day 11) | 6.8 (day 12) | 7.3 (day 13) | 8 (day 15) | compare to row 3 |

^6.6 x Sex-averaged pup weight ≤ Average adult female weight for a given adult mouse age (in weeks; see Top set). Annotated example: **2.1 grams** (a; sex-averaged pup weight 3 days after birth; see Bottom set) x 6.6 = 13.9 g, which is ≤ **Female-adult weight (b; 15.5 g)** at 6 weeks (see Top set). Conclusion: **Comparing rows 2 and 4 (c)**, a shelter shared between an **average litter (a)** and an **average adult Gough male (d)** any day *after* post-birth day 3 contains a total weight that *exceeds* that of an **average 6-week old adult pair** (e; without pups) sharing a shelter. Compare to Figures 1C, 4: Across the suckling period, Gough adult mice and pups do at times share a shelter.
<sup>//</sup>See example calculation in Table note ^.

Collectively, these lines of evidence demonstrate that litter size and the large size of adult and suckling Gough mice do not explain parental pup-sheltering behavior.

### Gough Island mice are less responsive than mainland mice to shelter disruption but not pup absence

To measure motivation to implement preferred pup-sheltering behavior, we conducted an experiment at 5 days after birth. For Gough Line 2, shelters were moved over unsheltered litters. For Mainland-U.S. mice, shelters were lifted away from sheltered litters and placed opposite them. Subsequently, the time it took for a pair to return their litter to their dominant sheltering mode (delay-to-behavior) was recorded. Gough Line 2’s median delay-to-behavior (*Mdn* = 3 days) was 3X larger than Mainland U.S.’s delay to behavior (*Mdn* = 1 day), a significant difference (*W* = 4; *N* = 16, *P* = 0.003, *r* = -0.75) (Figure 5A). Importantly, this experimental manipulation and its result were recorded during a period when pup placement depends nearly completely on parental behavior.

**Figure 5.**
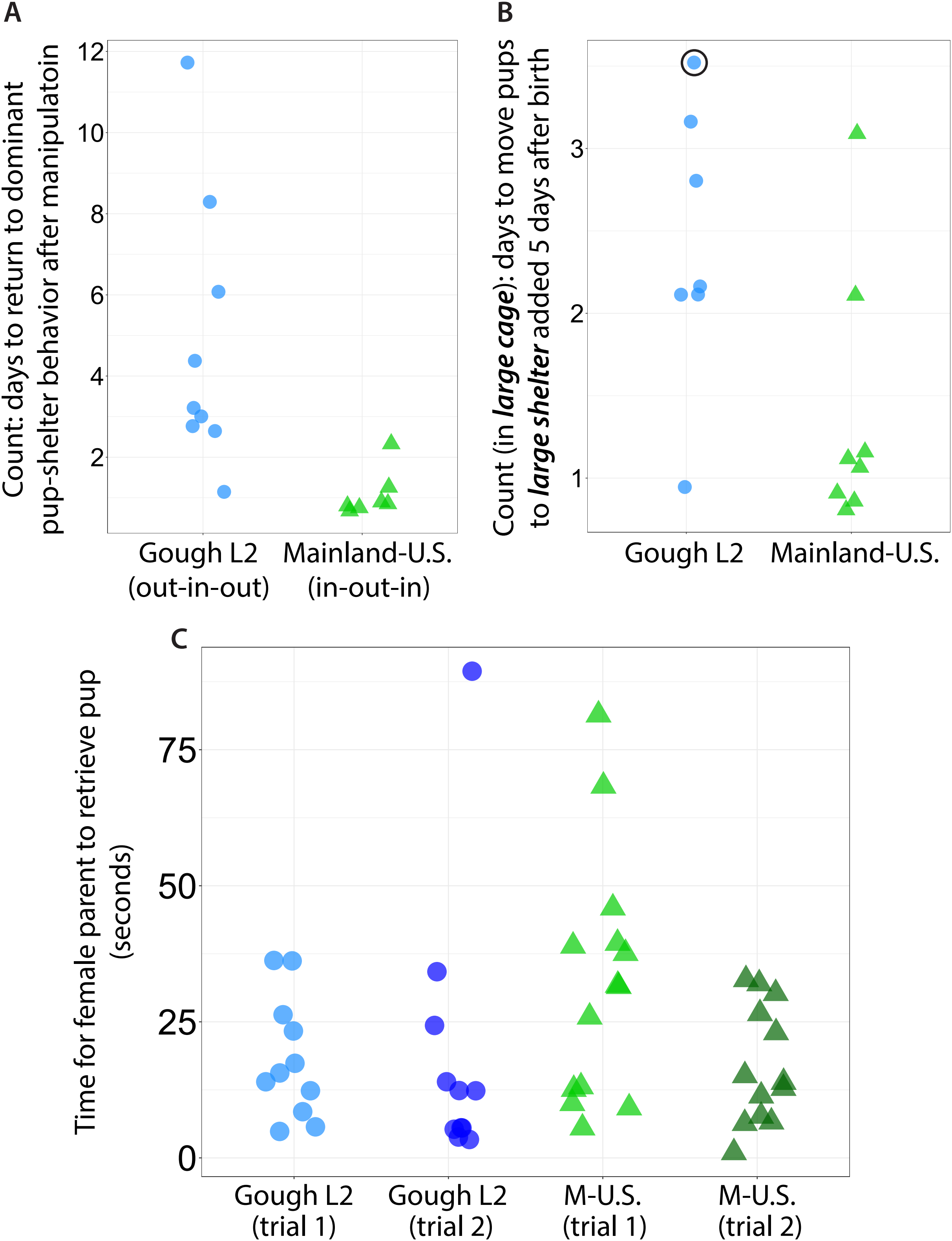
Pairs of Gough Island and Mainland house mice respond differently to shelter disruption but not pup absence. (A) For Gough Island Line 2 (Gough L2), when pups were outside the shelter (out), the shelter was gently lifted and placed over the pups (in) on day 5 post-birth. Days until pairs returned pups to their original position (out) were counted. For Mainland-U.S., when pups were inside the shelter (in), the shelter was gently lifted and placed on the opposite side of the cage (out) on day 5 post-birth. Days until pairs returned pups to their original position (in) were counted. (B) For post-parturition pairs of both Gough L2 and Mainland-U.S. mice housed in large cages, days until pairs moved pups into a large shelter provided on post-natal day 5 were counted. Actual y-axis value of Gough-L2 data point with black circular outline = 7 days; plotted as is to emphasize spread of data and median values (reported in Results). (C) Elapsed time to retrieval of first (Trial 1) or second (Trial 2) pup returned to female parent after full litter removed from cage.

To determine whether shelter size influences Gough Line 2 pup-sheltering behavior, we housed pairs in larger cages with larger igloos. Under these conditions, all surveyed Gough Line 2 (and Mainland-U.S.) pairs chose to house their pups within the large igloo from the date of birth onward. Therefore, we measured the delay-to-behavior after adding a large igloo 5 days after birth, where delay-to-behavior in this case was the number of days that lapsed before pairs moved exposed pups into the shelter. Gough Line 2’s median delay-to-behavior (*Mdn* = 2 days) was 2X larger than Mainland U.S.’s delay-to-behavior (*Mdn* = 1 day), a significant

As Gough Line 2 pairs take longer to move pups to a preferred location than Mainland-

U.S. pairs, we asked whether Gough mice were less interested in, or less anxious about, the absence of their pups. We used as a proxy for parental interest in pup well-being: The time lapsed until mothers successively retrieved two of their returned pups from the far side of the cage after the full litter had been removed for 1.5 minutes. There was no evidence for an effect of line or a line-by-trial interaction on the time for pup retrieval (where trial is pup1 vs. pup2) (*F*_1,45_ = 2.3, *P* = 0.14, ω = 0.03) (Figure 5C).

### Nesting and enclosure modification behaviors differ between Gough Island and mainland mice

We examined additional behaviors related to parenting, nesting, and environment modification. Nesting and enclosure modification behaviors exhibited by pairs were compared across lines and across pre-parturition and post-parturition time points (see Methods). The weight of bedding (or nesting material) inside a shelter differed by line and time point (*H*_3_ = 22.4, *P* < 0.001) (Figure 6A). *Post hoc* comparisons corroborated the observation that both Gough Line 2 and Mainland-U.S. pairs placed bedding within their shelters 7 days after pairing, but only Mainland-U.S. mice maintained bedding within their shelters after parturition (Figure 6A) (bedding weight in Gough Line 2 cages with pups was significantly less than Gough Line 2 cages prior to parturition (*difference* = 15; *critical difference* = 12.6) or Mainland-U.S. cages of any class (*differences* = 17.2, 23.8 and *critical difference*s = 13.6, 14.7 for pre-birth and post-birth bedding weight, respectively)). This observation is likely related to the fact that Gough mice maintained their pups outside of shelters (Figures 1, 2, and 4).

**Figure 6.**
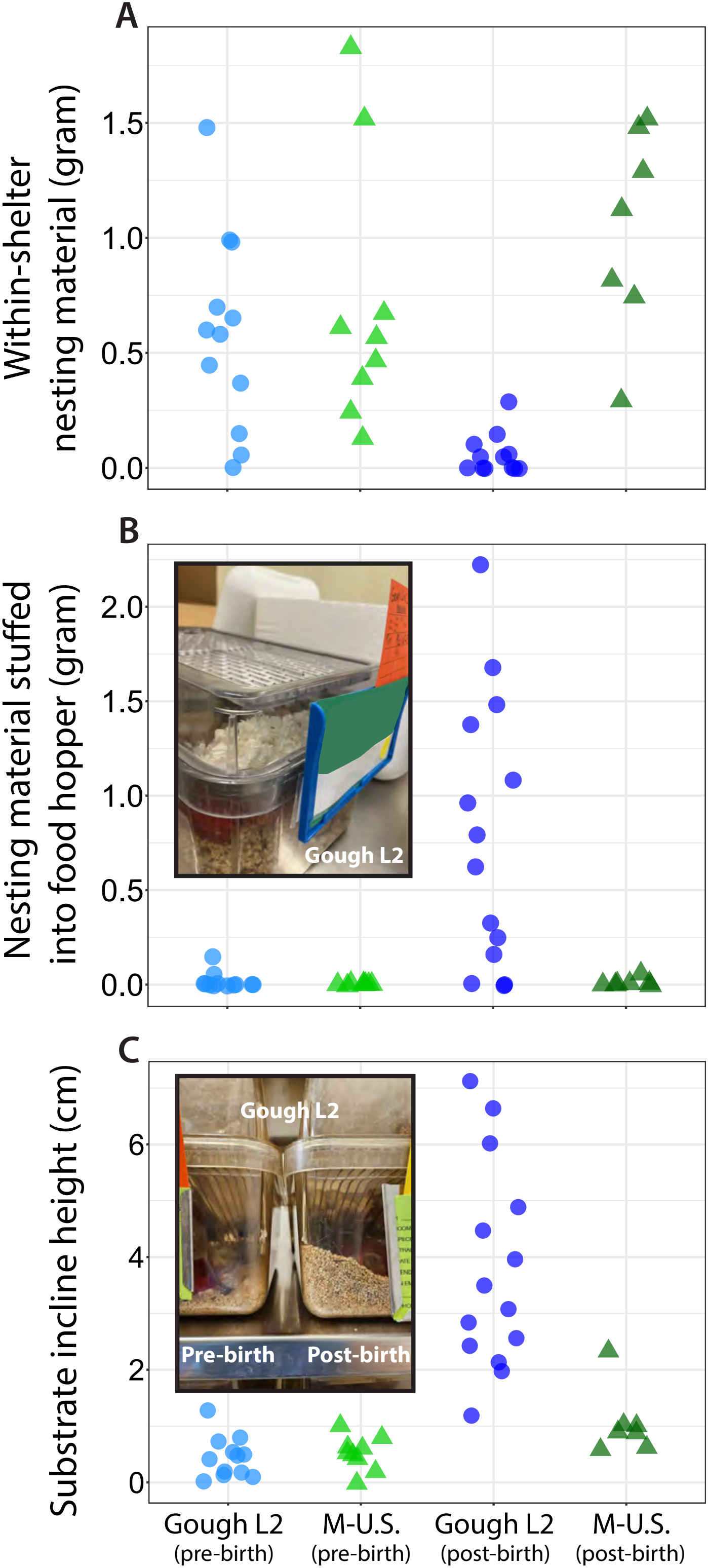
Nesting and enclosure modification behaviors differ between pairs of Gough Island and Mainland mice. (A) Weight of nesting material within the shelter by line and parturition period, before and after birth of a litter. (B) Weight of nesting material stuffed into the cage food hopper by line and parturition period, before and after birth of a litter. Inset photograph shows white nesting material stuffed into the food hopper of a Gough Line 2 pair after parturition. (C) Height of the incline by line and parturition period, before and after birth of a litter. Inset photograph shows a Gough Line 2 pair prior to parturition without a substrate incline (left) and a Gough Line 2 pair after parturition with a substrate incline (right).

One reason that Gough Line 2 pairs did not maintain nesting material within their shelters is because upon parturition they stuffed nesting material into the gaps between their cages’ food hopper rungs (Figure 6B). The weight of bedding (or nesting material) stuffed into the food hopper differed significantly by line and time point (*H*_3_ = 22.3, *P* < 0.001) (Figure 6B).

*Post hoc* comparisons supported the observation that Gough Line 2 pairs stuffed bedding material into their hoppers after they had pups (Figure 6B), while Mainland-U.S. pairs did not engage in this behavior prior to or after parturition. The hopper bedding weight was greater in Gough Line 2 pairs with pups than those without pups (*difference* = 14.7; *critical difference* = 12.4) and greater than Mainland-U.S. mice prior to parturition (*difference* = 17.3; *critical difference* = 14) and after (*difference* = 15.2; *critical difference* = 14.6). This finding likely explains why nesting material was rarely found within shelters while Gough pairs were caring for offspring (Figure 6A).

In a pattern like that observed for hopper stuffing (Figure 6B), the presence of a cage substrate incline differed significantly by line and time point (*H*_3_ = 30.5, *P* < 0.001) (Figure 6C). *Post hoc* comparisons reinforced the observation that, upon parturition, Gough Line 2 pairs with pups were significantly more likely than Gough Line 2 and Mainland-U.S. pairs without pups to push their cage’s substrate into an incline or berm. Steepness (or size) of the berm constructed by Gough Line 2 pairs with pups was greater than Gough pairs prior to parturition (*difference* = 24.2; *critical difference* = 12.7) and Mainland-U.S. mice prior to parturition (*difference* = 21; *critical difference* = 13.8). Although the all-pairwise *post hoc* comparison showed no significant difference in berm size between Gough Line 2 pairs post-parturition and Mainland-U.S. pairs post-parturition, a Wilcoxon rank-sum test returned a significant difference between these groups (*W* = 95, *N* = 21, *P* < 0.001, *r* = -74; Gough Line 2 *Mdn* = 3.3; Mainland-U.S. *Mdn* = 1). Berm height also differed significantly between Gough Line 2 and Mainland-U.S. pairs after parturition in all-pairwise Wilcoxon rank-sum tests with a Bonferroni multiple comparison control (*P* = 0.004, *r* = -74). Collectively, these results indicated that while caring for pups, Gough Line 2 pairs modified the substrate around their nest, which was, most often, outside of a shelter (Figure 6C; and Figures 1, 2, and 4).

## Discussion

In many species, parental usage of shelters and nests promotes offspring viability (Lewarch and Hoeksta, 2018; Deeming, 2023a; Deeming 2023b). Documenting inherited variation in parental care and decision-making among closely related species or populations is a valuable first step toward revealing the proximate and ultimate causes of parental behavior (Lynch and Hegmann, 1972; Kaplan et al., 2005; Dulac et al., 2014; Lewarch and Hoekstra, 2018). We showed that house mice from one of the world’s most remote locations, Gough Island, rear their offspring outside a shelter more often than mice from the mainland when raised in a common environment. We also uncovered variation in pup-sheltering and nesting-related behaviors among lines of Gough mice and among lines of mainland mice. These genetic differences confirm the evolution of nesting behavior in house mice (Plomin and Manosevitz, 1974; Lynch, 1992; Phifer-Rixey et al., 2018; Ferris et al., 2021) and demonstrate the evolution of shelter use for the first time.

Nest construction and use has long been a focus of studies on rodents in general, and rodent parenting behavior in particular (Sealander, 1952; King et al., 1964; Muul, 1968; Layne, 1969; Lynch and Hegmann, 1972; Lynch and Hegmann, 1973; Lynch, 1974; Lynch and Possidente, 1978; Vogt and Lynch, 1982; Bult and Lynch, 1997; Gaskill et al., 2013; Lewarch and Hoekstra, 2018; Phifer-Rixey et al., 2018; Ferris et al., 2021; Hutchings et al., 2025). Our documentation of differences in shelter use expands consideration of rodent parenting behavior to the utilization of abiotic structures for pup rearing. Furthermore, our results indicate potential evolutionary and physiological tradeoffs with shelter use. Beyond the decision of *when* to build a nest, *where* a nest is constructed and offspring are reared contributes to offspring viability as well. It cannot be taken for granted that because there is a sheltered location, parents will choose to use it as a nest or suckling site. While human-made shelters are routinely provided for husbandry and in behavioral studies of rodents (Eilam et al., 1999; König and Lindholm, 2012), it is less common to treat shelter use as an experimental variable. House mice are more active in habitats with complex structures and overhead cover (Jensen et al. 2003), suggesting behavioral decision-making with respect to shelter use. It is therefore reasonable to extend rodent responses to variability in shelter and structure availability to other behavioral conditions, including parenting. Gough mice evolved on an island without abundant human structures (Rowe-Rowe and Crafford 1992; Jones et al. 2003), making them an exceptional model for understanding how commensal organisms could evolve new behaviors when no such structures are available.

Organisms that colonize islands have repeatedly evolved a suite of morphological, physiological, and life-history traits that differ from their counterparts on the mainland, a phenomenon called the “island syndrome” (Adler and Levins, 1994; Baeckens and Van Damme, 2020; Gavriilidi et al., 2022). The same ecological causes involved in the evolution of these differences likely influence the evolution of behavior (Gavriilidi et al., 2022), including substantive changes in geographic range, resources, predation, and competition (Heaney, 1978; Adler & Levins, 1994; Raia & Meiri, 2006; Lomolino et al., 2012; Durst & Roth, 2015; Cuthbert et al., 2016; Itescu et al., 2020; Benítez-López et al., 2021; Ponti et al., 2023).

For human-commensal house mice, Gough Island’s unusual environment likely generated selection for altered or new behaviors. Gough mice are more willing to explore exposed spaces than mainland mice, travel further than mainland mice (Stratton et al., 2021; Stratton et al., 2023), and are more active than mainland mice in the diurnal period (Nolte and Payseur, 2025). Successful colonization of Gough Island by house mice could have required adaptation to environmental conditions conducive to adjustments in sheltering behavior. In addition to the general absence of human-made structures, the island is composed of steep volcanic rock, which includes lava tube caves up to 10-20 meters long that are frequented by mice (Cuthbert et al., 2011). Seasonally, the island is home to numerous breeding and brooding seabird species, many of which rear their chicks in burrows (Cuthbert and Hilton, 2004; Cuthbert et al., 2013). Mice frequent these burrows and predate on seabird chicks, with devastating consequences for the long-term health of the seabird populations (Cuthbert et al., 2013; Cuthbert et al., 2016). Also, mouse activity has been documented in various vegetation types on the island, from grasses to low-slung trees (Cuthbert and Hilton, 2004; Ryan and Cuthbert, 2008; Wace, 1961). As with burrows, these reports are related to predation of the island’s only passerine bird, the Gough Island bunting (Cuthbert and Hilton, 2004; Ryan and Cuthbert, 2008). While the behavioral connection to these island niches – caves, burrows, and island flora – is predatory, it is worth considering how mice could have adjusted to using these microenvironments for other purposes, including sheltering. In the absence of human-made shelters, Gough mice occupy a range of microhabitats, and prior to the 2021 eradication efforts (Samaniego et al., 2023), at high densities (Rowe-Rowe and Crawford, 1992; Cuthbert and Hilton, 2004; Cuthbert and Ryan, 2016). Both caves and seabird burrows could be considered ready-made underground shelters. What constitutes a shelter could be different for Gough mice than for their mainland counterparts.

Mice are the only terrestrial mammals on Gough Island. Unlike mainland mice, Gough mice do not experience terrestrial predation risks or interspecific competition. Moreover, there are no aerial predators on the island. The defensive response of prey is influenced by the dynamics of feeding opportunities, the distance from the predator, the speed of the predator, and the identity of the predator (Ydenberg and Dill, 1986; Lima and Dill, 1999; Blumstein, 2003; Eilam, 2005; Stankowich and Cross, 2006; Yilmaz and Meister, 2013; Riskind and Rector, 2018). Access to shelters or refugia also affects prey response (Kramer and Bonenfant, 1997). In the absence of many predatorial cues and with ready access to refugia in the form of vegetation, burrows, and caves (Wace, 1961; Cuthbert and Hilton, 2004; Cuthbert et al., 2011; Ryan and Cuthbert, 2008), Gough parents may assess threats to themselves and their offspring differently than mainland mice. Reduced pup-sheltering by Gough parents could reflect diminished perception of predatorial threat and/or an extension of their willingness to explore exposed spaces (Stratton et al., 2021; Stratton et al., 2023).

In contrast to the possible connection between reduced predation and diminished parental prioritization of pup sheltering, Stratton et al. (2021) demonstrated that Gough mice respond to a predator cue, fox urine, indistinguishably from mainland mice. This finding must be accounted for when considering the effects of predator absence on pup-sheltering behavior in Gough mice. It is possible that parental predatory risk assessment on behalf of their offspring evolved in Gough mice through neurological sensory mechanisms that are less influenced by scent detection and processing. One aspect of our data can be viewed through this lens. In a large mouse cage, with a large shelter, Gough mice preferred to shelter their pups. As the pup-sheltering choices of Gough mice do not appear to be based on body size (Figures 3 and 4; Supplemental Table 5), the decision to use the large shelter in the large cage is not motivated by a desire for more space within the shelter. Instead, it is possible that the larger cage exceeds a threat-assessment threshold in Gough parents and therefore elicits a move-pups-to-shelter response. Distance to predatorial threats, and presumably the monitoring of those distances, is an established component of models that seek to explain, conceptually and empirically, prey responses to predators (Ydenberg and Dill, 1986; Lima and Dill, 1999; Blumstein, 2003; Eilam, 2005; Yilmaz and Markus, 2013; Riskind and Rector, 2018). Gough mice might have evolved an expanded tolerance for spatial threat monitoring while parenting – hence their relaxed sheltering behavior in standard-sized cages relative to mainland mice – but have not lost it completely, as evidenced by the use of a shelter in an expanded range (cage). The additional finding that in a large cage, Gough pairs take twice as long as Mainland-U.S. pairs to secure their pups within an added shelter (Figure 5B) indicates that even this response might be dampened in Gough mice. Thus, anxiogenic responses to predator cues in Gough mice might be processed differently depending on their sensory detection, whether that be by scent (fox urine; Stratton et al., 2001) or via spatial monitoring, as evidenced by pup-sheltering behavior in two different cage sizes.

Another factor that could contribute to Gough mouse pup-sheltering behavior is the energetic tradeoff between self-investment and investment in pup growth and survival (Dulac et al, 2014; Han et al., 2017). In house mice, the presence of pups is known to suppress individual drive to obtain food (Han et al., 2017). Perhaps Gough parents devote the energy they save from ensuring their pups are sheltered to foraging, territory monitoring, mate acquisition, or other activities. The preference of Gough parents to position their pups outside a shelter might allow the parents to engage in multiple behaviors simultaneously, or at least without rigid spatial boundaries that would require energy to enforce (Barnett and Hocking, 1981). Neural pathways involved in appetite control seem to be distinct from those involved in responding to pups (Tsuneoka et al., 2013; Wu et al., 2014; Han et al., 2017), suggesting these traits could evolve independently. Gough mice might be valuable models for exploring the neural underpinnings of the pup/personal investment tradeoff.

Our results indicate that Gough pup-sheltering decisions are less definitive and less temporally enduring than mainland pup-sheltering decisions. Relative to mainland parents, Gough parents exhibited more dynamism in the sheltering of their pups across the suckling period (Figure 1), across the diurnal period (Figure 4), and between parturitions (Figure 3). These observations indicate dampened motivation for pup positioning when compared to mainland mice. Moreover, the relatively lower proportion of partial observations among Mainland-U.S. pairs relative to Gough Line 2 pairs might indicate a greater attachment to sheltering among Mainland-U.S. parents or pre-weanlings, or both (Figure 3A, B). Additionally, to the extent that partial observations could reflect the increasing mobility of maturing pups, these differences mirror the reported greater mobility and activity of Gough mice relative to Mainland-U.S. mice (Stratton et al., 2023, Nolte and Payseur, 2025).

In addition to unique pup-sheltering behavior, Gough Line 2 mice exhibit remarkable nesting and cage-habitat modification behaviors relative to Mainland-U.S. mice. In particular, our data suggest that after parturition, Gough parents exert energy to modify the environment around their pups rather than maintain pups in a shelter. This modification includes shoving the cage substrate into steep inclines along the walls of the cage and stuffing bedding into available overhead gaps (created by the rungs of the food hopper). In contrast, Mainland-U.S. pairs spend the vast majority of their time in the provided shelter with their pups and bedding. One plausible hypothesis to be drawn from these observations is that in the absence of human-made structures and predators, Gough mice evolved a repertoire of behaviors to modify their natural surroundings to provide shelter for their pups. Gough Island soil is readily manipulated, as indicated by the many burrowing seabird species that frequent the island (Cuthbert et al., 2013). An earthen berm would offer some protection to pairs and their offspring. Additionally, it is known that Gough Island buntings use grass to construct nests (Cuthbert and Hilton, 2004; Ryan and Cuthbert, 2008). This grass, along with other vegetation – and even seabird feathers and down – could be used by Gough mice to fill gaps in berms or other sought-out shelters, including bird burrows and low-lying vegetation (Wace, 1961; Cuthbert and Hilton, 2004; Ryan and Cuthbert, 2008; Cuthbert et al., 2013). Above, we discussed the possibility that Gough mice opted to use the large shelters in the large cages because a behavioral response to spatial monitoring was triggered. Alternatively, perhaps the Gough mice used the shelter because they could not reach the food hopper in the large cages and therefore felt exposed without any self-constructed overhead covering. Unusual parenting behaviors exhibited by Gough mice might be a window into re-directed behavioral efforts towards environment modification and shelter building.

While we uncovered no evidence that Gough mice pup-sheltering behavior depends on litter size, there could still be a connection to their unusually large size (Gray et al., 2015; Nolte and Payseur, 2025). In rats, duration, frequency, and timing of bouts of pup suckling are a function of the body temperature of the nursing mother and the pups (Croskerry et al., 1978; Woodside et al., 1980; Leon et al., 1990). Avoidance of hyperthermia, especially its seizure-causing effects on an overheated brain, is a major physiological motivation for nursing female rats to moderate their attention to growing pups (Burger and Fuhrman, 1964; Woodside et al., 1980; Leon et al., 1990). Peak and reduced rat body temperature follow a circadian rhythm, and female rats nurse more often during the diurnal period when the circadian-regulated body temperature is lowest (Leon et al., 1990). The impact of elevated body temperature on lactation bouts in house mice is mixed (Gamo et al., 2016; Kolbe et al., 2022; Hoffman et al., 2023; Zhang et al., 2025). Perhaps this heterogeneity reflects line-specific genetic and physiological diversity in the mechanisms governing parent-offspring contact. Given that Gough mice gain weight rapidly compared to Mainland-U.S. mice (Gray et al., 2015; Nolte and Payseur, 2025) and that they manifest dynamic circadian pattens of activity (Nolte and Payseur, 2025; and this report, Figure 4A, C), Gough mice might have greater average body and neural temperatures than mainland mice, or body temperatures that fluctuate throughout the circadian cycle in a manner than diverges from mainland mice. Such differences could affect Gough pup-sheltering behavior. High body temperature in Gough mice relative to mainland counterparts could promote the nurturing of pups in exposed, cool surroundings. Additionally, the documented extreme weight of growing Gough pups (Gray et al., 2015; Nolte and Payseur, 2025) could permit Gough parents to direct their energy away from maintaining their pups in a shelter for thermoregulatory purposes without the cost of losing them to exposure.

Gough Island mice make different parenting decisions than the mainland mice we tested. Relative to mainland mice, Gough Island mice shelter their pups less frequently, exhibit dampened motivation to dictate pup position, and exert energy to modify the environment around their pups. These observations promote Gough Island mice as a system to study both the ecological and evolutionary drivers of diversity in parenting decisions, as well as the genetic and neural mechanisms mediating these behaviors.

## Data availability statement

Data tables used to generate results are included in Supplemental Table 1.

## Author contributions

MJN contributed the following: Conceptualization, Data curation, Formal analysis, Investigation, Methodology, Project administration, Supervision, Visualization, Roles/Writing - original draft, and Writing - review & editing. MLM contributed the following: Data curation, Investigation, and Visualization. EAP contributed the following: Data curation and Investigation. JG contributed the following: Investigation. BAP contributed the following: Funding acquisition, Resources, Supervision, and Writing - review & editing.

## Acknowledgements

We thank the incredible animal care staff and administrators at the UW-Madison Charmany Instructional Facility for assistance in maintaining our research mouse colony during data collection. We thank the following individuals for their assistance in data collection: Erin Blase, Dorian Buening, Julie Chen, Jenna Cohen, Jenna Ehlert, Catherine Eldridge, Lea Goren, Rachel Hughes, Nur Johari, Amos Kaldor, Liane Keys, Brianna Konitzer, Erin Lalor, Megan Latsch, Megan Matalamaki, Tyra Moyer, Maria Nieto-Meza, Maggie Osterhaus, Nikki Prado, Hannah Van Rossum, Sophia Salemi, Claire Walker, Paige Walters.

## Supplemental Figure Captions

**Supplemental Figure 1.**
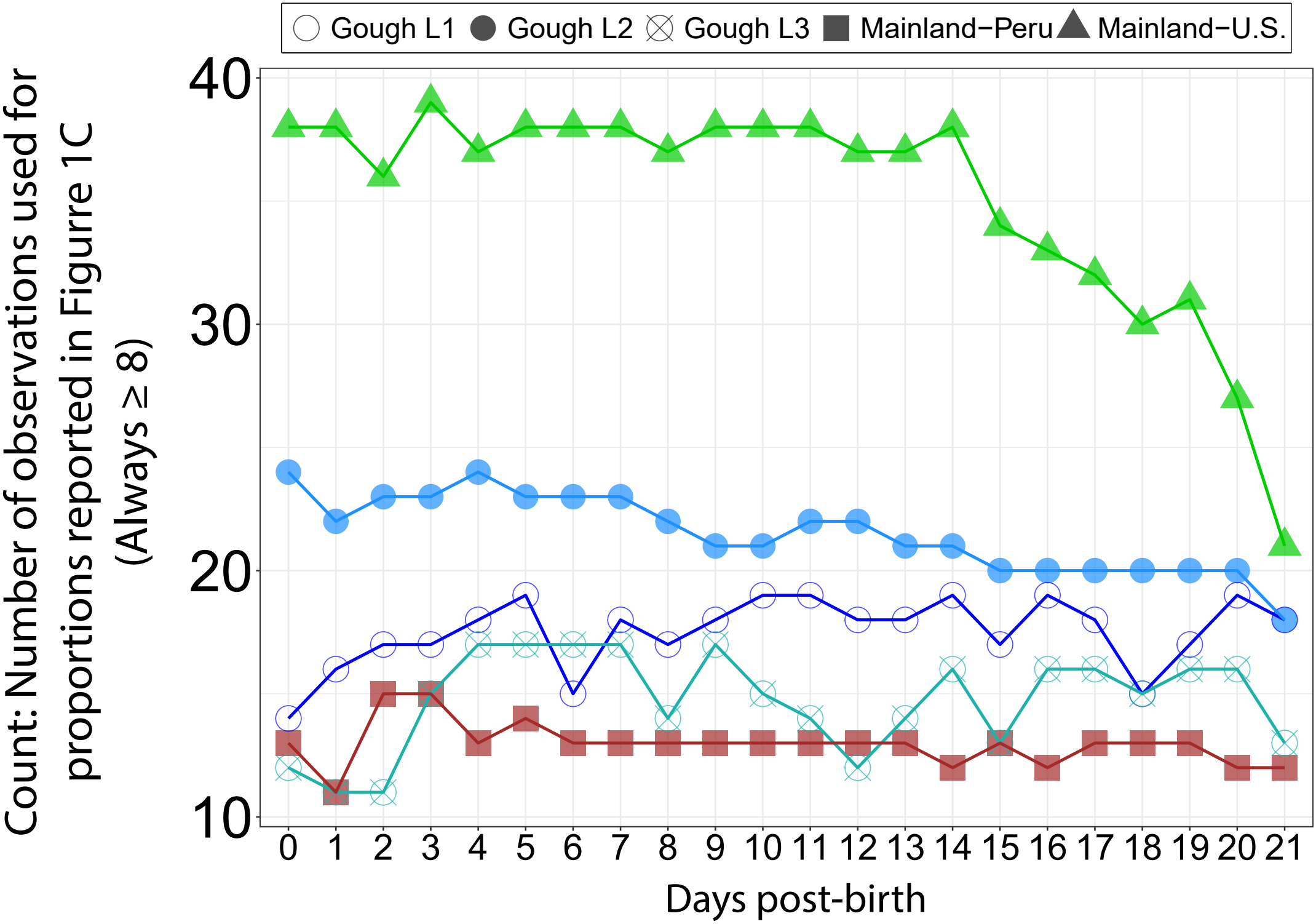
The count of pairs contributing to the following metric in Figure 1C: Proportion of pairings with pups outside shelter. Eight or more pair observations contributed to each data point.

**Supplemental Figure 2.**
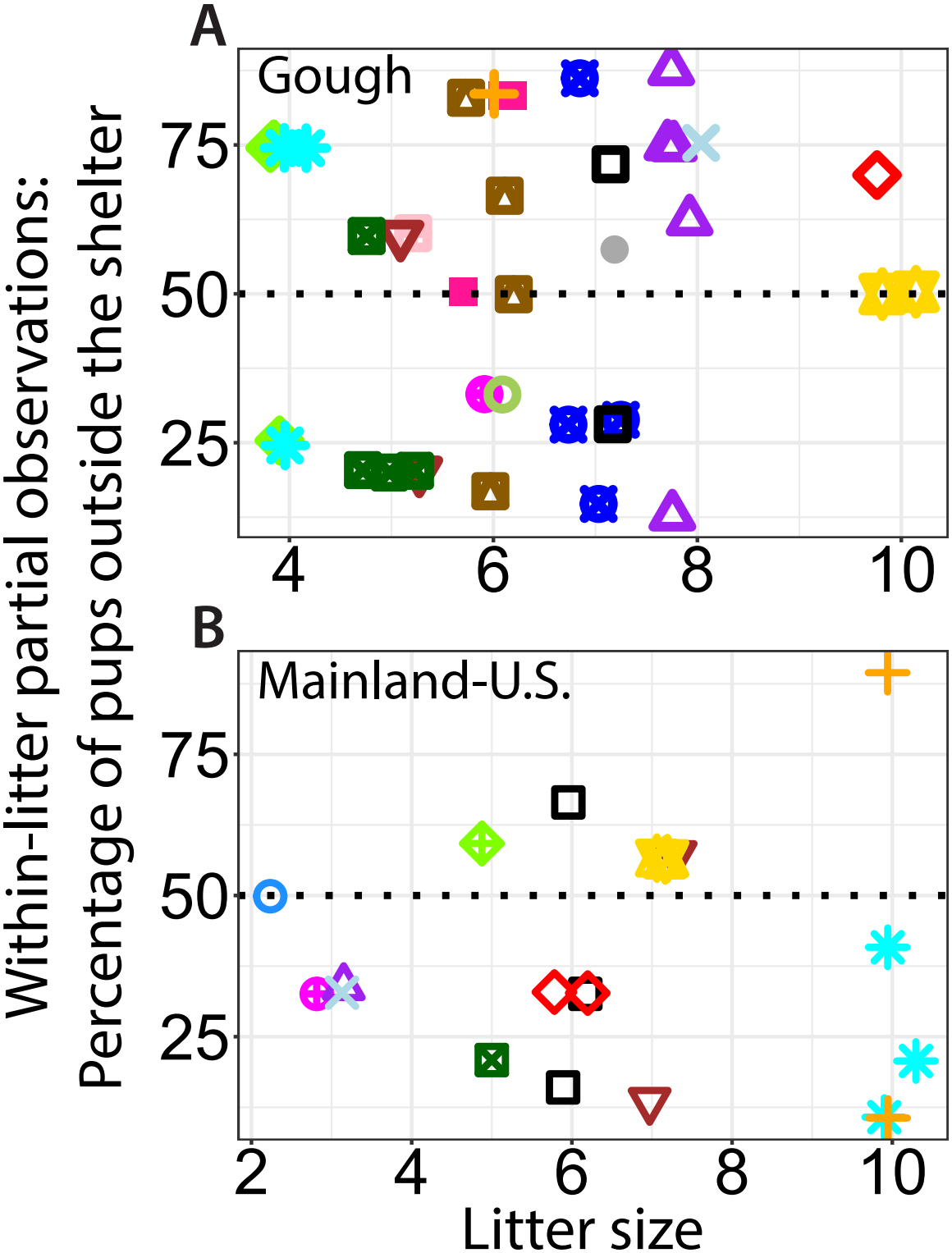
Partial pup-sheltering behavior is not determined by litter size, a proxy for pup body size. (A, B) Point-shapes represent partial observations recorded any day within post-natal days 11-21, where a partial observation is defined as a case wherein a subset of pups were recorded in or out of the shelter at the same time. Repeated point-shapes indicate that more than one partial observation was recorded for a given pair. Horizontal dotted line emphasizes the y-axis position that indicates when half of the pups were in and half of the pups were out of the shelter. Correlations between litter size and the within-litter percentage of pups outside the shelter were tested separately for Gough Line 2 and Mainland-U.S. pairs by fitting a binomial generalized linear mixed-effects model (using a logit link function) with random intercepts for pairs, because some pairs provided more than one partial observation. (A) For Gough Line 2, litter size did not predict whether more within-litter pups were outside the shelter (Estimate = 0.07, SE = 0.08, z = 0.92, *p* = .36). For each additional unit increase in litter size, the odds of increasing the number of pups outside the sheltered altered by a non-significant factor of 1.08 (95% Wald CI: [0.92, 1.26]). The random intercept for pairs captured minimal variation among groups (Variance = 0.03, SD = 0.18). (B) For Mainland-U.S. mice, litter size did not predict a greater percentage of pups outside the shelter (Estimate = -0.03, SE = 0.09, z = -0.34, *p* = .74), increasing litter size increased the odds of unsheltered pups by a non-significant factor of 0.97 (95% Wald CI: [0.82, 1.15]), and the random intercept for pairs captured minimal variation among groups (Variance = 0.04, SD = 0.20).

**Supplemental Figure 3.**
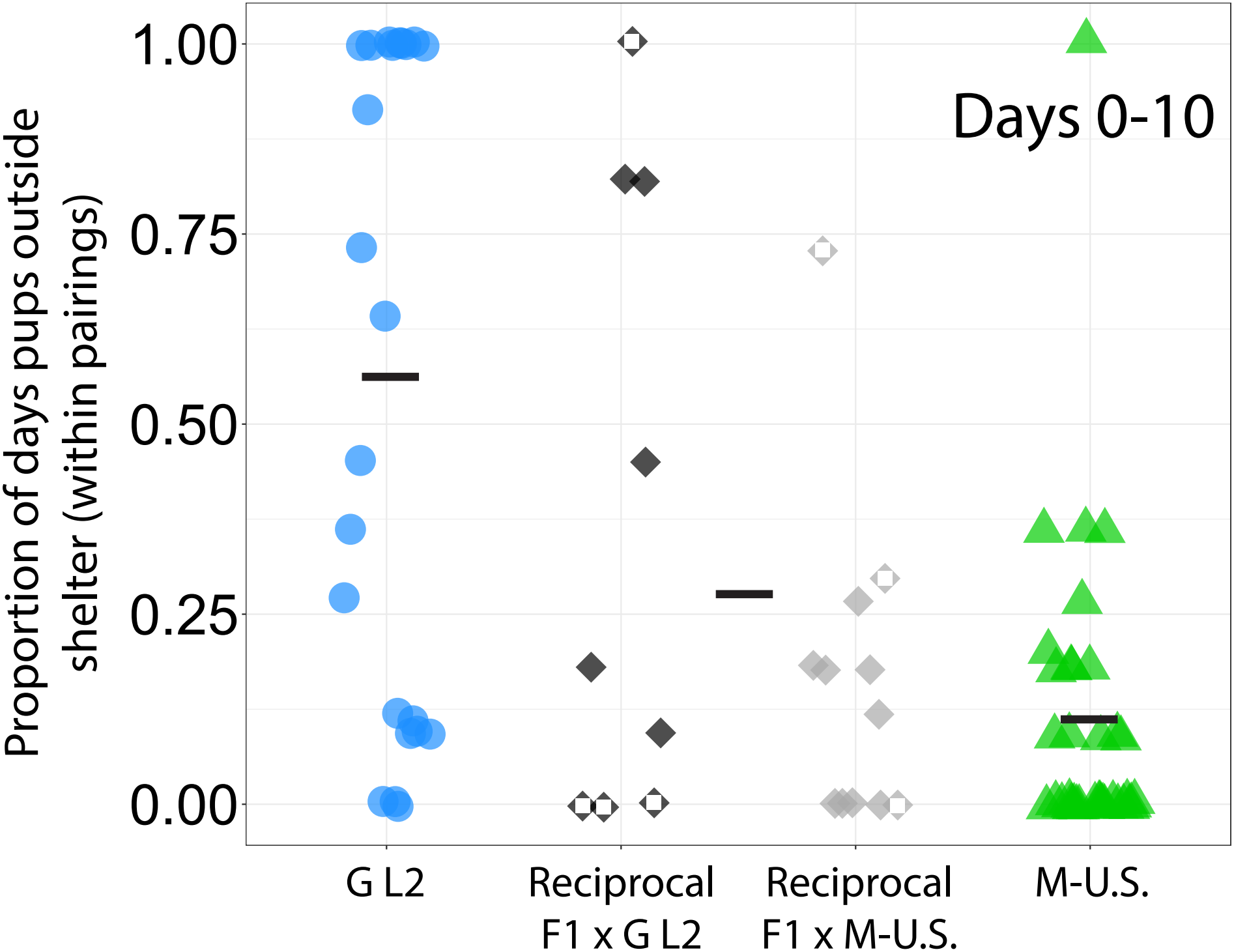
Pup-sheltering differences from post-natal days 0-10 in pairs of Gough Island-Line 2 (GL2), Mainland-U.S. (M-U.S.), reciprocal F1 x GL2, and reciprocal F1 x M-U.S. house mice. Within-cross mean proportion of days pups recorded outside a shelter indicated by horizontal bars. Horizontal bar with diagonal flags represents the overall mean proportion of time that pups are outside a shelter when behaviorally influenced by F1 mice – obtained from taking the average between the averages of both reciprocal F1 cross types (diamonds). Spotted diamonds indicate the F1 partner is female.

**Supplemental Figure 4.**
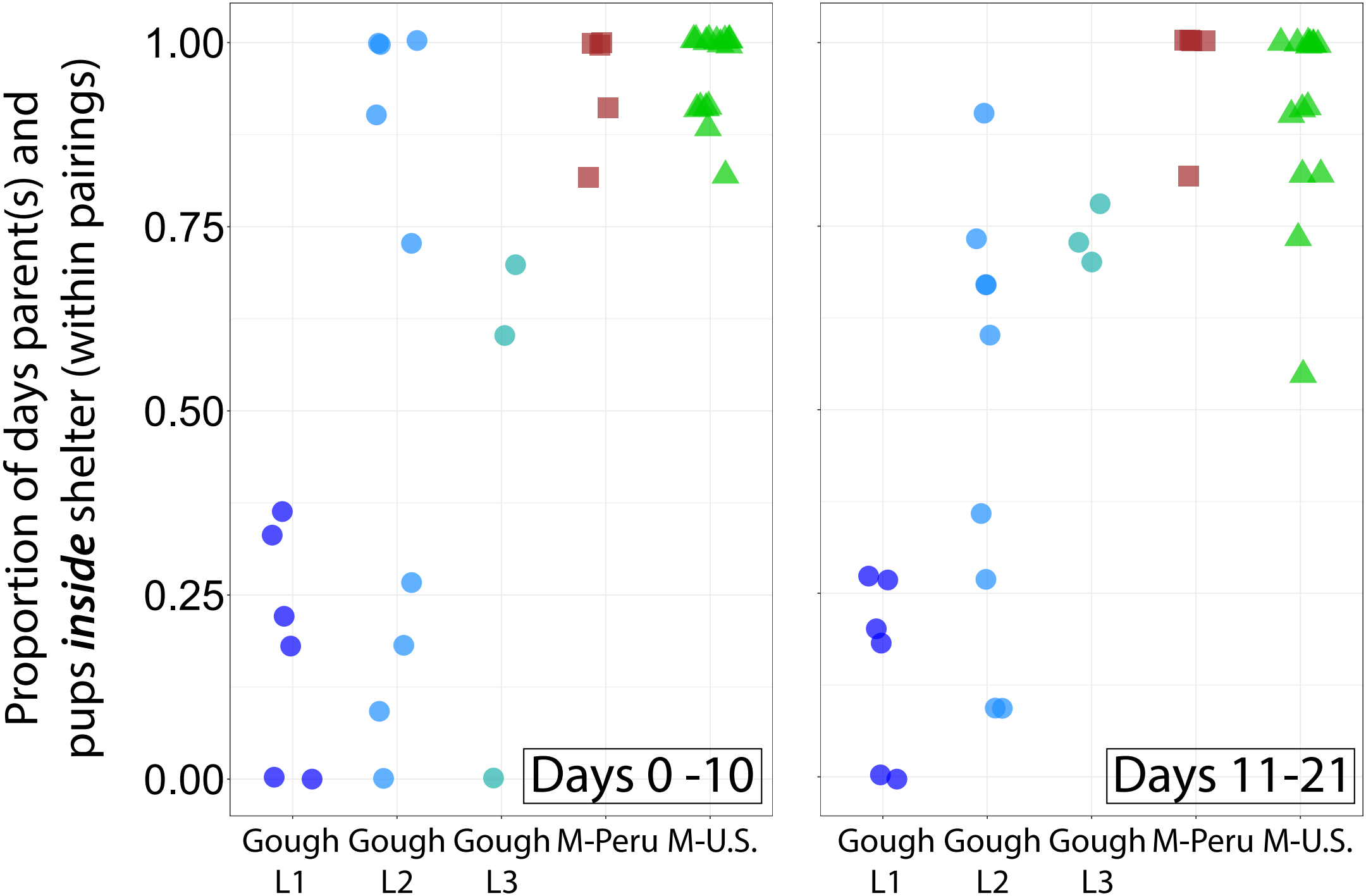
Pup-sheltering behavior is not determined by litter size, a proxy for pup body size. Point-shapes represent proportion of days that one or both parents were *inside* the shelter with their pups from either post-natal days 0-10 or 11-21. Only pairs whose pup-sheltering behavior throughout the suckling period was recorded twice, for two different parturitions, are included in the plot. Eight or more observations contributed to each data point.

**Supplemental Figure 5.**
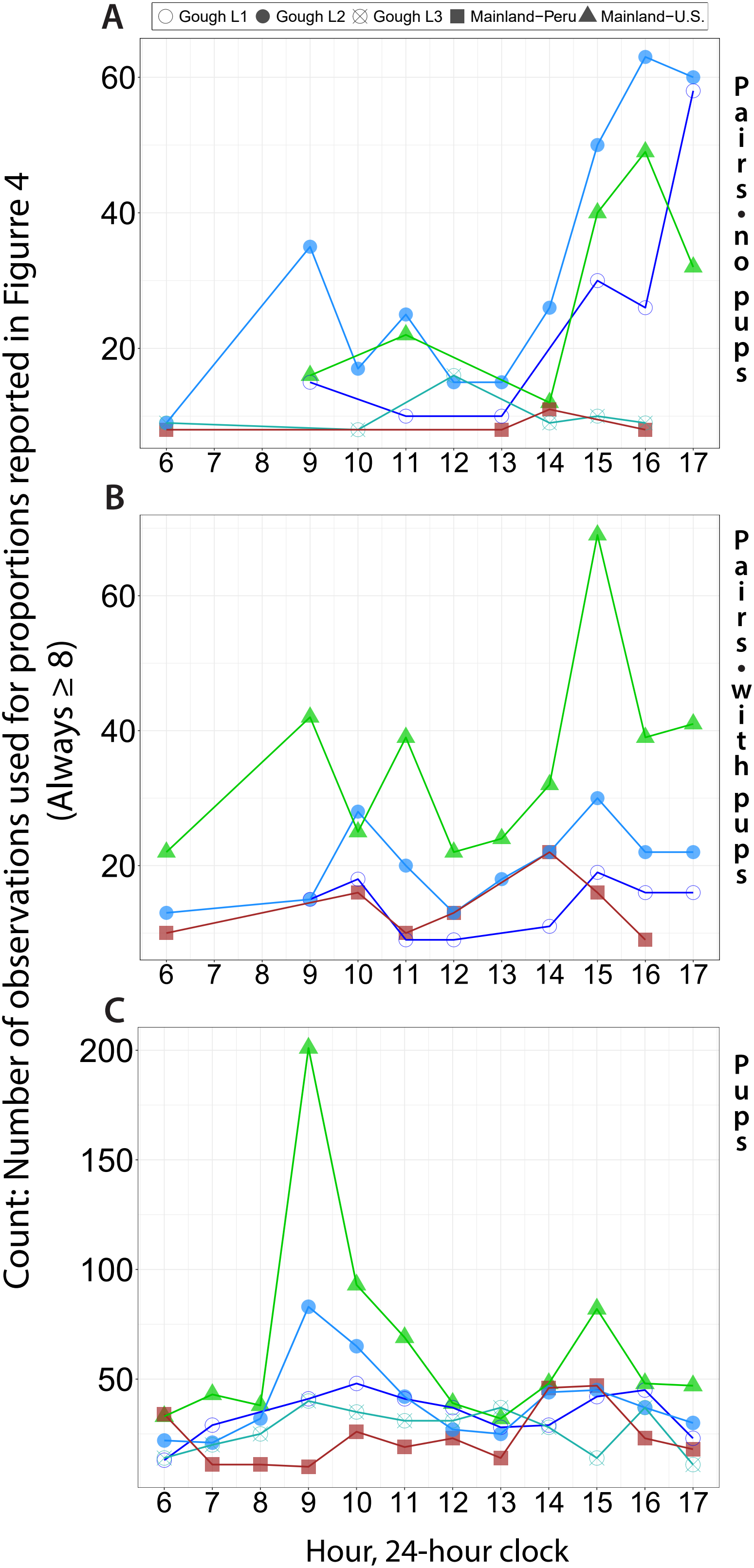
The count of pairs or mice contributing to the following metrics presented in Figure 4: (A) Proportion of both parents outside their shelter in the absence of pups; (B) Proportion of one or more parents outside shelter when pups are present; (C) Proportion of pairings with pups outside shelter. Eight or more pair observations contributed to each data point.

